# Expanding Conformational Priors Improves Experimental Ensemble Refinement of Long Intrinsically Disordered Proteins

**DOI:** 10.64898/2026.12.19.775530

**Authors:** Irawati Roy, Chandramouli Natarajan, Santosh Parajapati, Anand Srivastava

## Abstract

Faithfully sampling the full conformational landscape of intrinsically disordered proteins (IDPs) remains exceptionally difficult due to their rugged, flat free-energy surfaces and extreme structural heterogeneity. To match experimental averages, researchers frequently resort to reweighting generated conformations using frameworks such as Bayesian inference or maximum entropy. However, a critical pitfall of these methods is their inability to create missing states, as they can only redistribute structures already present in the prior. Here, we address this limitation by building a hybrid prior using short all-atom molecular dynamics simulations of conformations sampled by different coarse-grained models. Refining this combined ensemble against small-angle X-ray scattering (SAXS) and nuclear magnetic resonance (NMR) observables enables robust population redistribution. For very long IDP systems such as the low-complexity domain of hnRNPA1 (A1-LCD) and *α*-synuclein, which are extremely challenging to sample, coarse-grained models access expanded regions of conformational space that are absent in atomistic priors. Rather than collapsing onto a single source, reweighting integrates these complementary regions, driving distinct shifts in long-range contact organization—particularly for aromatic and sequence-distant contacts. Leave-one-source-out validation demonstrates that source ensembles are non-interchangeable and removing any one of them changes how the remaining conformations must compensate. Together, these findings support a new strategy that could be generalized for complex IDP systems: first broaden the conformational prior, and let experimental data dictate population weights.

## Introduction

Intrinsically disordered proteins (IDPs) do not settle into one stable three-dimensional structure under physiological conditions. They move through broad ensembles of conformations separated by modest free-energy differences. That flexibility is central to how many IDPs recognize multiple partners, respond to their surroundings, and participate in signaling, transcription, RNA metabolism, and biomolecular condensation. It also makes capturing their conformational landscapes unusually difficult. For an IDP, a useful structural model has to tell us more than which conformations are possible. It must also tell us how often those conformations are populated. ^1^

Experiments provide crucial information about these ensembles, but most measurements report averages over many conformations. Small-angle X-ray scattering (SAXS) is sensitive to global dimensions and overall chain shape. Nuclear magnetic resonance (NMR) observables such as chemical shifts are more directly related to the local backbone environment and transient secondary structure. Both views are informative, but neither uniquely defines an IDP conformational ensemble. Different structural distributions can produce similar average signals, especially when the number of measured observables is small compared with the molecular degrees of freedom. Experimental data are most useful when interpreted alongside a physical model that supplies a plausible set of structures.^2,3^

All-atom molecular dynamics (MD) simulations can provide that structural detail. In principle, an accurate force field and sufficient sampling should give both the accessible conformations and their equilibrium populations. However, in practice, IDPs are sensitive to small imbalances in backbone preferences, side-chain interactions, electrostatics, and protein-water interactions. Early biomolecular force fields were developed largely around folded proteins and often produced disordered chains that were too compact.^4^ Later models improved backbone torsions and the balance between protein and solvent interactions. Important examples include TIP4P-D water, a99SB-disp, CHARMM36m, and force fields developed specifically with disordered proteins in mind.^4–7^ These developments have moved the field forward considerably, although no single force field is uniformly accurate for every sequence and every structural observable.

Small errors in the interaction model can become more consequential as the chain length increases. Slightly over-stabilized contacts between different amino-acid pairs may favor compact conformations more strongly than they should. Instead, if the balance favors interactions with water too strongly, the ensemble may become overly expanded. Studies that adjusted protein-water interactions or introduced targeted non-bonded corrections have shown how modest parameter changes can produce substantial shifts in IDP dimensions and contact patterns.^8,9^ In other words, an imperfect description of local sequence chemistry can be amplified across the many possible intrachain interactions, changing the overall dimensions and organization of a long disordered chain.

Sampling adds another layer of difficulty. The number of possible chain arrangements increases rapidly with sequence length, while transient aromatic, hydrophobic, and electrostatic contacts can slow transitions between different conformational regions. Some transitions are difficult even without a single large energetic obstacle. A chain may have many ways to fluctuate within one region but relatively few arrangements that allow it to enter another. Finding those rare connecting arrangements creates an entropic bottleneck: the difficulty lies partly in how few routes are available among the many conformations that the chain can explore. This distinction between the size of conformational space and the barriers separating its regions has long been recognized in statistical-mechanical descriptions of protein conformational search.^10^

Enhanced-sampling methods such as replica exchange molecular dynamics (REMD), replica exchange with solute tempering (REST2 and REST3), replica exchange with hybrid tempering (REHT), and metadynamics can accelerate transitions and extend exploration.^11–15^ Their cost and tuning requirements also grow with system size. Replica-based methods can mix slowly between simulation conditions.^13^ Bias-based methods depend on collective variables that may not describe several coupled structural changes at once. REHT was developed in part to improve conformational exchange by tempering both the protein and its surrounding solvent, including transitions hindered by slow solvent reorganization.^14^ More fundamentally, enhanced sampling cannot remove a thermodynamic preference that is already built into the force field. It can help a simulation discover additional states, but it does not guarantee that those states will have the correct equilibrium populations.^16^

For long IDPs, these limitations form a useful three-part picture: conformational space expands rapidly with chain length, small force-field biases can accumulate along the chain, and difficult transitions slow the exploration of that already vast space (Figure 1). None of the three problems acts in isolation. Together, they make it possible to run a long, technically sophisticated simulation that still samples the wrong balance of structures.

**Figure 1:**
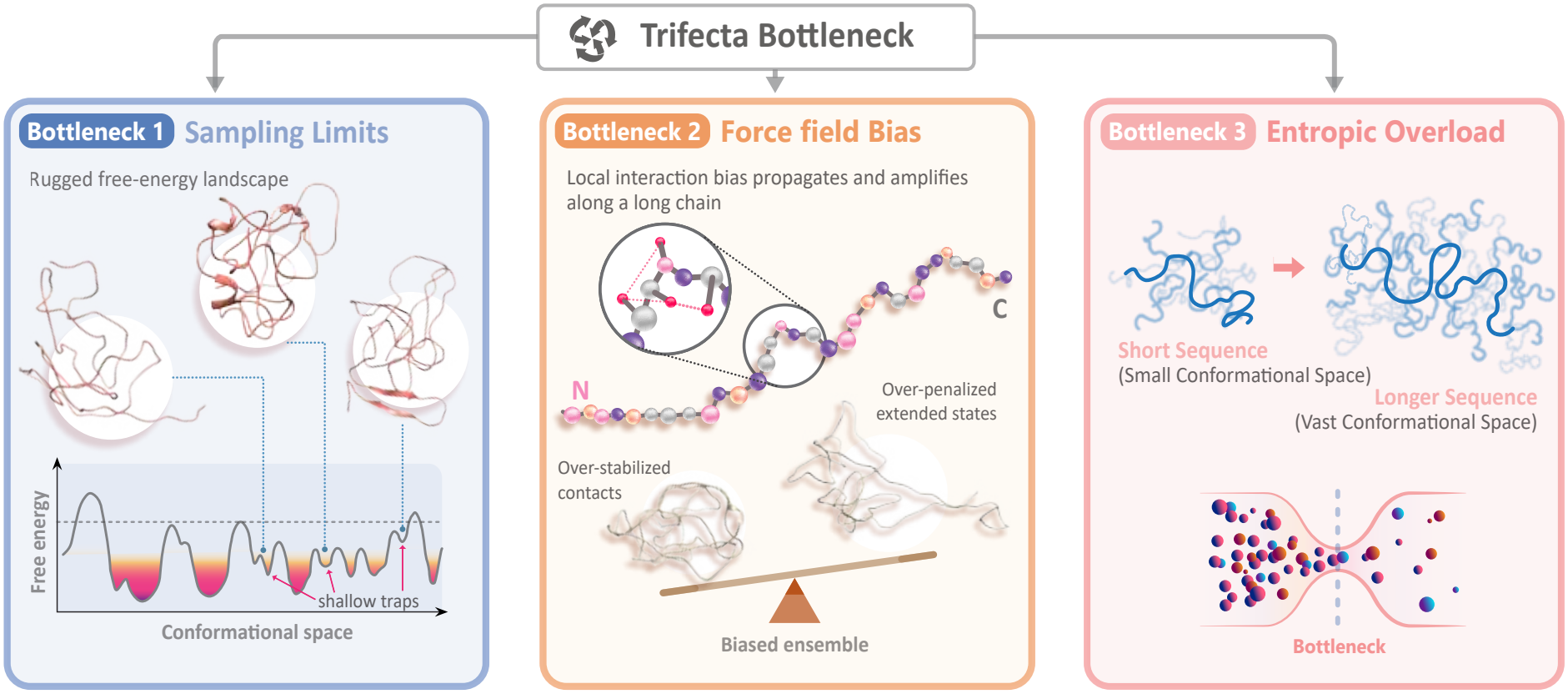
Three coupled bottlenecks in atomistic simulations of long IDPs. A rugged free-energy landscape can trap the simulation in only a small local conformational space; in addition, small interaction biases can accumulate along the polymer and shift ensemble populations; and increasing chain length opens a rapidly growing conformational space. The figure is intended as a conceptual summary rather than a quantitative model.

Low-complexity domain of hnRNPA1 (A1-LCD) and *α*-synuclein (*α*S) provide useful test cases because both are long enough for these issues to become visible while remaining accessible to detailed simulation and experiment. A1-LCD is a 135-residue low-complexity domain with a mixture of polar, charged, glycine-rich, and aromatic sequence features.

Aromatic residues are important to the behavior of low-complexity domains, but their influence is entangled with solvation, electrostatics, and chain connectivity rather than acting as a single independent control knob.^17^ *α*-synuclein with 140 residues, has a different sequence organization: a relatively basic N-terminal region containing imperfect repeats, a hydrophobic central region commonly called the NAC region, and an acidic C-terminal tail. These differences affect its transient contacts and the balance between expanded and compact conformations.^18^ Computational sequence-design studies involving A1-LCD have shown how sequence rearrangements can alter chain dimensions and long-range contacts, and selected variants were also tested experimentally.^19^ The two proteins provide distinct tests of how well a simulation represents the global conformations of a long disordered chain.

REHT has already shown encouraging results for a smaller IDP. In the original study by Appadurai *et al.*, the method was applied to Histatin 5, a highly disordered 24-residue peptide. The REHT ensemble sampled a more expanded distribution of *R_g_* than REST2, and its calculated dimensionless Kratky profile closely followed the experimental SAXS data. The same study also found improved agreement with experimental NMR chemical shifts, without first reweighting the simulated ensemble.^14^ This was an important demonstration that improved sampling, including changes in protein hydration, could bring a simulated IDP ensemble closer to experiment. Additionally, Wu *et al.* applied REHT to the long disordered arms of the PP2A-B56*δ* holoenzyme, using cryo-EM structures to provide the molecular context. Their simulations revealed greater arm flexibility and exposure of a binding pocket, although complete opening of the arms was not observed. ^20^ These studies establish REHT as a useful enhanced-sampling approach, but do not by themselves show that its sampling is sufficient to reproduce ensemble-averaged measurements for substantially longer IDPs.

We examined the REHT ensembles of A1-LCD and *α*S directly against experiment. Their dimensionless Kratky profiles are compared with the experimental SAXS measurements in Figure 2. For A1-LCD, the simulated profile follows the experimental trend at low *qR_g_* but departs from it at larger *qR_g_*. A similar discrepancy appears for *α*S, where the experimental curve continues to rise at larger *qR_g_* while the simulated profile remains comparatively flat. The corresponding *R_g_* distributions also indicate that both REHT ensembles favor smaller chain dimensions than suggested by experiment (Figure S1). Unlike the encouraging Histatin 5 result, these longer systems retain clear differences from the experimental measurements. The comparison does not tell us whether the discrepancy is due to incomplete sampling or force-field bias. It does show that a more extensive search for conformations need not be sufficient to recover the correct balance of structures.

**Figure 2:**
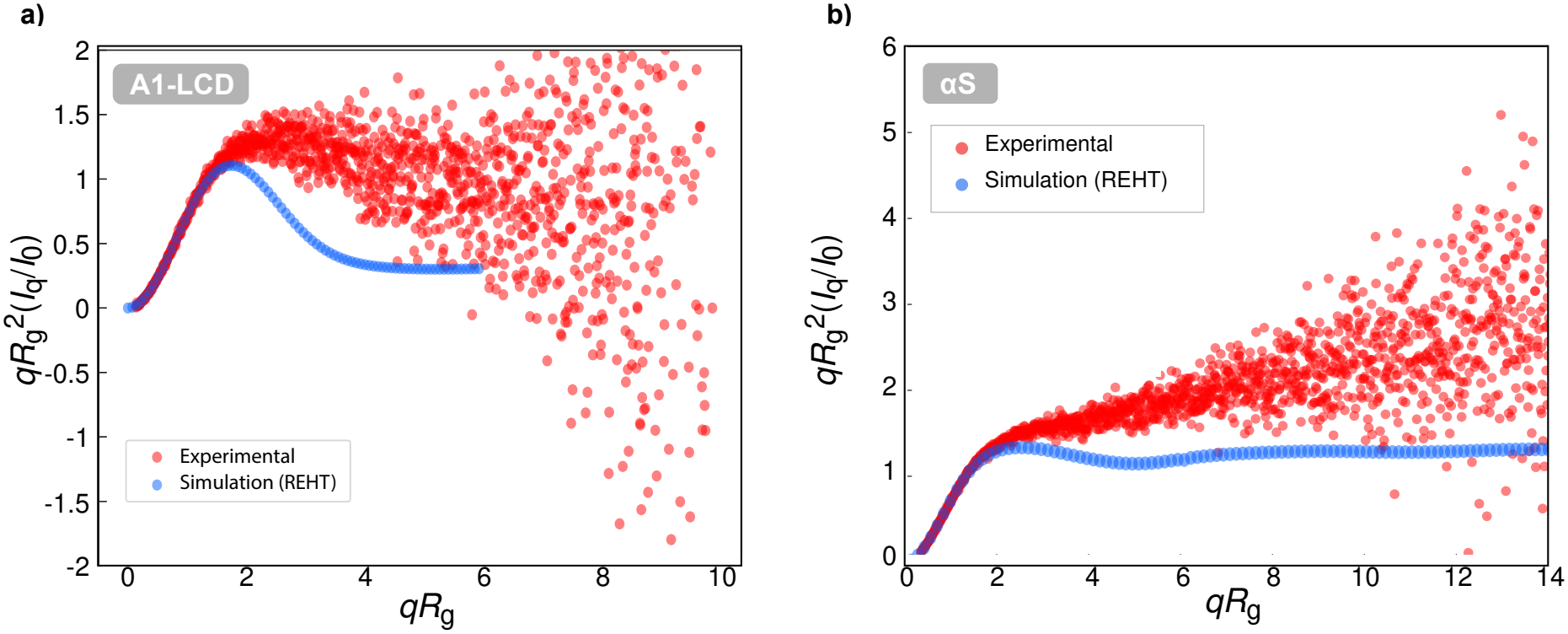
Comparison of experimental and simulated dimensionless Kratky profiles for the starting REHT ensembles of (a) A1-LCD and (b) *α*-synuclein. The simulated profiles reproduce the initial low-*qR_g_* behavior but deviate from experiment at larger *qR_g_*, indicating differences in the global conformational distributions sampled by the atomistic simulations.

Bayesian/maximum-entropy (BME) reweighting offers an attractive way to combine such simulations with experiments. The structures in the prior ensemble are kept, but their statistical weights are adjusted so that ensemble averages agree more closely with measured observables. The maximum-entropy restraint discourages unnecessary movement away from the original distribution, so the posterior remains as close to the prior as the experimental restraints allow.^3^ This framework is particularly appealing for IDPs because SAXS and NMR chemical shifts probe different structural scales and can be brought together without forcing the ensemble toward one representative structure. Recent work has shown that reweighting can improve agreement with experiment and, when different force fields already sample overlapping regions, can reduce some of the apparent differences among them.^21,22^

There is, however, a hard limit. Reweighting can only change the probabilities of conformations that already exist in the prior. If an expanded state is essentially absent, no set of weights can create it. The optimizer may instead concentrate weight on a few rare frames, producing a small effective ensemble and a fragile result.^23^ Prior coverage is part of the inference problem itself. For instance, REHT ensembles of A1-LCD clearly show that they are far away from the experimental *R_g_* value (Figure S1) and would constitute a poor prior ensemble.

Coarse-grained (CG) simulations give us a practical way to address that limitation. By reducing molecular detail, they can explore global chain dimensions and long-range organization more broadly than an explicit-solvent all-atom simulation of the same system. They do not carry the same local atomic information, but that difference is useful here. The atomistic and CG ensembles contribute complementary pieces: the former offers local structural detail, while the latter can supply global conformations that are rare or absent in the atomistic trajectory. Selected CG structures can then be backmapped to atomic resolution,^24^ relaxed through short all-atom simulations, and combined with the reference ensembles before reweighting.

In this work, we follow this strategy for A1-LCD and *α*S. We first compare the reference atomistic ensembles with conformations sampled by three CG models: Mpipi, ^25^ SOP-IDP,^26^ and SOP-multi-*π*.^27^ The ABSINTH A1-LCD trajectory^17^ and the 73-*µ*s *α*S trajectory from the D.E. Shaw group^4^ were used as the reference atomistic ensembles for A1-LCD and *α*S, respectively. From each of the two SOP-derived CG trajectories, we randomly select 1000 conformations for backmapping and subsequent all-atom simulations. Mpipi is included in the CG comparison but not in the backmapped atomistic prior. We then examine how the resulting atomistic ensembles occupy a shared conformational landscape and how their populations change after maximum-entropy reweighting against experimental observables, following the framework of Borthakur *et al.*^22^

For A1-LCD, we investigate which conformational regions gain or lose statistical weight, how the enriched populations differ in their residue contacts and aromatic interactions, and how the reweighted result changes when an entire source is removed. For *α*S, we examine the contribution of individual conformational clusters by removing each cluster in turn and repeating the reweighting process. We assess the effect of this process on population change for the a99SB-disp reference trajectory^4^ (henceforth mentioned as a99SB-disp reference or simply, reference) and the two SOP-derived atomistic trajectories. Together, these analyses address a question that comes before experimental refinement itself: does the starting ensemble contain a sufficiently broad set of structures for the experimental data to select among?

## Methods

Our workflow combines complementary conformational sampling with experimental ensemble refinement (Figure 3). The main steps are summarized below, beginning with the comparison between reference atomistic ensembles and coarse-grained simulations, followed by backmapping, atomistic propagation, and maximum-entropy reweighting.

**Figure 3:**
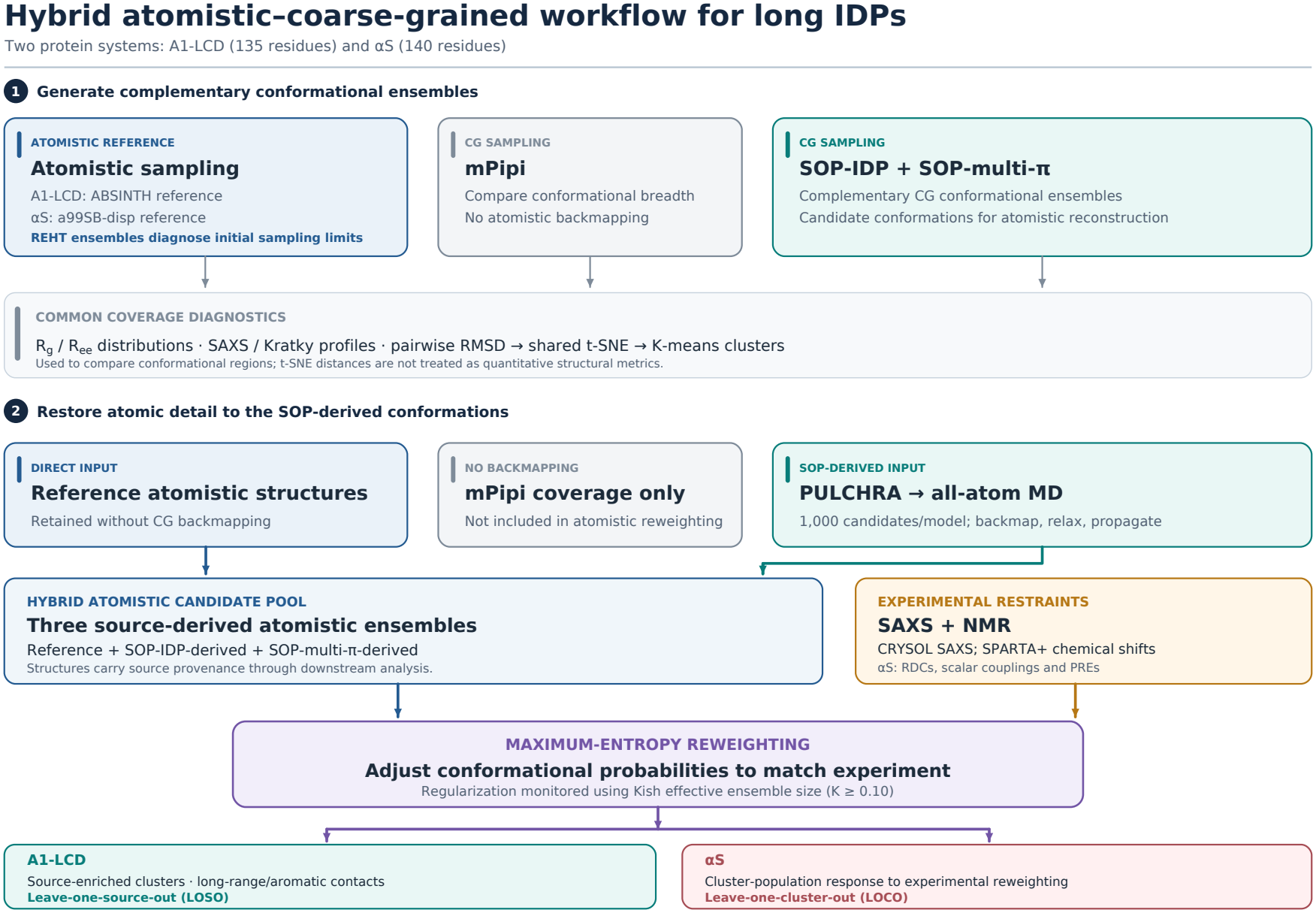
Overview of the hybrid atomistic-coarse-grained workflow used for A1-LCD and *α*-synuclein. Reference atomistic ensembles were compared with conformational sampling from Mpipi, SOP-IDP, and SOP-multi-*π*. Selected conformations from the two SOP-derived ensembles were backmapped and propagated using all-atom molecular dynamics. The resulting atomistic conformations were used for maximum-entropy reweighting against experimental observables. Source-enrichment and leave-one-source-out analyses were performed for A1-LCD, while leave-one-cluster-out analyses were performed for *α*-synuclein.

### All-atom REHT simulations

The present study considers the 135-residue low-complexity domain of hnRNPA1, A1-LCD, and the 140-residue protein *α*-synuclein (*α*S). The A1-LCD all-atom ensemble was generated with CHARMM36m^28^ in explicit TIP3P water^29^ using GROMACS 2016.5 together with PLUMED 2.4.1. The protein was solvated with a minimum buffer of 1.2 nm and 0.15 M NaCl. On the other hand, *α*S all-atom REHT ensemble was generated with the a99SB-disp force field^4^ and the a99SB-disp water model using GROMACS 2022.5 patched with PLUMED 2.8.3.^30,31^ The protein was solvated with a minimum buffer of 1.5 nm, and a salt concentration of 0.15 M NaCl was used. Na or Cl ions were used to neutralize the system’s charge. Energy minimization used 50,000 steepest-descent steps, followed by 1 ns NVT and 1 ns NPT equilibration. Production dynamics used a 2 fs integration step, Nosé-Hoover temperature control,^32^ particle-mesh Ewald electrostatics,^33^ a 1 nm short-range cutoff, and LINCS bond constraints^34^ for bonds involving hydrogen atoms. The A1-LCD REHT sampling used 30 replicas spanning 300-500 K for the Hamiltonian ladder and 300-330 K for the temperature ladder. The A1-LCD sampling used 25 replicas spanning 300-400 K for the Hamiltonian ladder and 300-330 K for the temperature ladder. Exchange between adjacent replicas was attempted every 1 ps and snapshots were saved every 10 ps. In the case of A1-LCD, each replica was propagated for 1000 ns. However, each *α*S replica was simulated for only 100 ns. In our REHT runs, the mean exchange probabilities were approximately 0.21 and 0.16 for A1-LCD and *α*S, respectively. The analysis in this manuscript focuses on the physical, base-temperature (300 K) ensemble.

### Coarse-grained ensembles

To broaden the conformational space available for subsequent refinement, we considered coarse-grained (CG) ensembles generated using three sequence-dependent models: Mpipi, SOP-IDP, and SOP-multi-*π*.^25–27^ These models provide different descriptions of residue-level interactions and allow conformational sampling at a lower computational cost than explicit-solvent atomistic simulations. The SOP-IDP model represents the protein using backbone and side-chain interaction sites, while SOP-multi-*π* modifies the non-bonded interactions involving aromatic residues to better describe aromatic-aromatic and cation-*π* interactions. For both A1-LCD and *α*S, the SOP-based simulations were carried out at 298 K for 10 *µ*s using Langevin dynamics^35^ with a relaxation time of 20 ps and an integration time step of 10 fs. Configurations were saved every 1 ns. Electrostatic interactions were treated using a Debye-Hückel screened potential. For A1-LCD, the NaCl concentration was 150 mM, with an inverse Debye screening length of *κ* = 0.126 Å*^−^*^1^. For *α*S, the corresponding values were 200 mM and *κ* = 0.145 Å*^−^*^1^.

For both proteins, the three CG models sampled overlapping but distinct ranges of global chain dimensions. Their radius of gyration (*R_g_*) and end-to-end distance (*R_ee_*) distributions, together with the corresponding SAXS comparisons where available, are shown in Figures S2-S4. These comparisons were used to assess the conformational coverage of the different CG ensembles. For the SAXS comparison of A1-LCD, Mpipi conformations that could not be successfully backmapped were excluded from the analysis.

### Hybrid-prior construction

To construct the hybrid atomistic ensemble, 1000 conformations were randomly selected from each of the SOP-IDP and SOP-multi-*π* trajectories for each protein. These configurations were reconstructed at atomic resolution using a PULCHRA-based backmapping procedure.^24^ The reconstructed structures were subsequently used to initiate all-atom molecular dynamics simulations after energy minimization. For both proteins, all-atom simulations were carried out with the a99SB-disp force field^4^ and the a99SB-disp water model using GROMACS 2022.5.^30^ Each reconstructed structure represented a separate system. Each structure/system was solvated with a minimum buffer of 1.5 nm, and a salt concentration of 0.15 M NaCl was used. Na or Cl ions were used to neutralize the system’s charge. For each system, energy minimization was performed for 50,000 steps using the steepest-descent algorithm, followed by 1 ns NVT and 1 ns NPT equilibration runs in which the protein was position-restrained. Later, a short 5 ns production run was performed in the NPT ensemble without any constraints using a timestep of 2 fs. The system temperature was maintained at 300 K using a Nosé-Hoover thermostat.^32^ The pressure was maintained at 1 atm using Parrinello–Rahman barostat.^36^ The hydrogen bonds were constrained using the LINCS algorithm.^34^ Non-bonded forces were calculated with a 1.2 nm cutoff and long-range electrostatic forces were calculated using the particle mesh Ewald method.^33^

This allowed the conformations sampled at reduced resolution to undergo further exploration with an atomistic description of the protein. The resulting atomistic trajectories were combined with the reference atomistic ensembles to construct a three-source conformational pool for each protein. Thus, the hybrid prior for a given protein contained its respective reference atomistic ensemble and two additional ensembles derived from SOP-IDP and SOP-multi-*π* sampling. These ensembles were subsequently compared within a common representation of the conformational landscape and used for the maximum-entropy reweighting described below.

### SAXS and NMR observables

For A1-LCD, the experimental SAXS and NMR data were taken from the study of Martin *et al.*,^17^ carried out in the Mittag laboratory. The SAXS measurements correspond to the dilute-solution SEC-SAXS data reported for the A1-LCD Δhexa construct. Experimental backbone chemical shifts were obtained from Biological Magnetic Resonance Bank entry 50017 (DOI: 10.13018/BMR50017), which contains the ^1^H, ^13^C, and ^15^N assignments reported for the same construct. In the present analysis, the matched C*α*, C*β*, carbonyl C, backbone N, and amide H chemical shifts were used together with SAXS during ensemble reweighting. For *α*-synuclein, experimental SAXS data,^21,37^ NMR chemical shifts (Biological Magnetic Resonance Bank accession number 16300),^38^ residual dipolar couplings (RDCs),^39^ three-bond backbone ^3^*J* scalar coupling,^40^ and paramagnetic relaxation enhancements (PREs)^39,41,42^ were used as experimental restraints leading to total of 1293 restraints. Note that all these data were compiled and provided along with Borthakur *et al.*^22^

For comparison with the experimental SAXS data, SAXS profiles of both proteins were calculated for individual conformations using CRYSOL.^43^ Calculated intensities were placed on the experimental *q* grid and normalized using the same convention as the experimental profile before reweighting. Importantly, an adjustable scale factor was not fitted separately to each conformation. Such a frame-specific fit could partially absorb genuine structural differences between conformations before their statistical weights were optimized. NMR chemical shifts were calculated for individual structures with SPARTA+, and only nuclei for which corresponding experimental values were available were retained.

### Maximum-entropy reweighting

The simulated ensembles were refined against experimental data using the maximum-entropy reweighting framework developed by Borthakur *et al.*^22^ We adapted their published workflow and code to the present A1-LCD and *α*-synuclein ensembles. The underlying idea is as follows: the statistical weights of the simulated conformations are adjusted to improve agreement with experiment, while keeping the reweighted ensemble as close as possible to the original simulation ensemble.

For an ensemble containing *N* conformations, the starting weights were uniform, *w_i_*^(0)^ = 1*/N*. Following maximum-entropy reweighting, the weight of conformation *i* takes the form

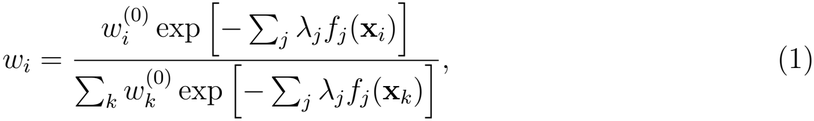

where *f_j_*(**x***_i_*) is the calculated value of experimental observable *j* for conformation *i*, and *λ_j_* is the corresponding Lagrange multiplier. The multipliers were optimized with the L-BFGS-B algorithm. In this way, experimental agreement is improved by redistributing probability among conformations already present in the ensemble rather than by generating new structures.

We followed the regularization strategy introduced by Borthakur *et al.*, in which the strength of the different experimental restraints is set using the effective size of the reweighted ensemble. In the original formulation, the uncertainty associated with each restraint is written as

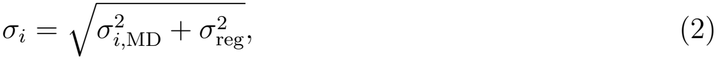

where *σ_i,_*_MD_ accounts for uncertainty in the calculated observable and finite sampling, while *σ*_reg_ controls the overall strength of that experimental data type. The values of *σ_i,_*_MD_ were estimated during preparation of the reweighting inputs following the block-analysis procedure used in the original implementation.

The amount of ensemble retained after reweighting was monitored using the normalized Kish effective sample size,

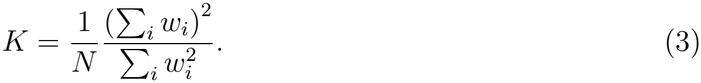

For normalized weights, *K* = 1 corresponds to the original uniformly weighted ensemble, whereas smaller values indicate that the posterior probability has become concentrated onto progressively fewer conformations.

Regularization parameters were selected following the two-step procedure of Borthakur *et al.* First, each experimental data type was considered separately over a broad range of *σ*_reg_ values. For each data type, we selected the smallest regularization value that retained a Kish ratio of at least *K* = 0.10. This step establishes the relative restraint strengths of the different experimental observables. All data types were then combined, and a second scan was performed using a common scaling factor applied to these data-type-specific regularization values. The smallest global scaling factor that again maintained *K ≥* 0.10 was used for the final reweighting.

For A1-LCD, the reweighting included backbone C*α*, C*β*, C, N, and H chemical shifts together with SAXS data. For *α*-synuclein, the larger experimental set additionally included residual dipolar couplings, scalar couplings, PRE profiles, and SAXS data. For A1-LCD, in addition to reweighting each ensemble separately, we reweighted the combined ensemble comprising conformations from ABSINTH, SOP-IDP, and SOP-multi-*π*. To examine how the reweighted ensemble depends on the availability of conformations from each source, we removed one source at a time and repeated the reweighting using the remaining two ensembles. The population of each retained source was calculated as the sum of the final MaxEnt weights of its conformations. The mean *R_g_* was calculated using these same weights. We also calculated the root-mean-square error (RMSE) with respect to the experimental data for each observable separately and compared it with the corresponding RMSE obtained when all three ensembles were included.

### Low-dimensional projection, clustering, and structural analysis

To compare conformations sampled by different models on the same landscape, the trajectories entering each comparison were first brought together into a common representation using only C-*α* atoms. Pairwise structural RMSDs were calculated between all conformations and supplied to t-distributed stochastic neighbor embedding (t-SNE) as a precomputed distance matrix. The RMSD matrices were generated using C-*α* atoms with GROMACS and were checked for symmetry before projection. All source ensembles being compared were projected together, so differences in their occupancy could be read from a shared two-dimensional map rather than from independently generated projections.

We explored t-SNE perplexities from 100 to 2000 in increments of 100. The projections were generated with two output dimensions, an early-exaggeration factor of 10, a learning rate of 100, 3500 optimization iterations, and a random seed of 42. K-means clustering was then applied directly to each t-SNE projection, testing 20-100 clusters in increments of 10 with 10 initializations per fit. To avoid choosing a partition solely from its appearance in two dimensions, each solution was evaluated using silhouette scores in both the t-SNE representation and the original pairwise-RMSD space. The product of these two scores was used to guide the choice of perplexity and cluster number.

Because different downstream analyses were based on different shared t-SNE projections, the corresponding cluster assignments were used separately for each analysis. The A1-LCD source-enrichment and structural analyses used the 20-cluster solution obtained at a t-SNE perplexity of 1000. For *α*-synuclein, the free-energy and cluster-population analysis used the shared perplexity-500 projection with 20 clusters, whereas the leave-one-cluster-out analysis used a 20-cluster partition of the perplexity-1900 projection. The same cluster assignments were retained when comparing populations before and after experimental reweighting.

For the projected free-energy landscapes, the probability density of each source was calculated on a 100 *×* 100 grid spanning the full shared t-SNE map. Equal frame weights were used for the unweighted landscapes, whereas the final MaxEnt weights were normalized within each source before constructing the reweighted landscapes. The resulting two-dimensional probability histograms were smoothed with a Gaussian kernel (*σ* = 1.5 bins) and converted to

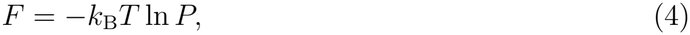

using *T* = 300 K, with the minimum shifted to zero. These surfaces were used to visualize changes in conformational occupancy. Since t-SNE does not preserve the metric or volume of the original conformational space, the resulting landscapes were interpreted qualitatively; in particular, distances between remote regions and apparent barrier heights were not assigned a direct thermodynamic meaning.

Cluster populations were calculated as the fraction of frames assigned to each cluster in the unweighted ensemble and as the sum of the normalized MaxEnt weights after reweighting. For the population plots, clusters were ordered according to their mean *R_g_*. This allowed population changes to be viewed alongside global chain dimensions without using *R_g_* itself to define the clusters.

For A1-LCD, the common atomistic conformational representation comprised 5000 conformations from ABSINTH and 5100 conformations each from the SOP-IDP- and SOP-multi-*π*-derived atomistic trajectories. The conformations, cluster assignments, calculated experimental observables, and MaxEnt weights were associated with one another according to their respective positions in the original trajectories, accounting for differences in the order in which the trajectories were combined for the different analyses.

For A1-LCD, we further compared how strongly the common clusters were populated by ABSINTH and SOP-multi-*π*. For each cluster, we calculated the difference between its populations in the two independently reweighted ensembles, with positive and negative values indicating a preference for SOP-multi-*π* and ABSINTH, respectively. To select the clusters for structural analysis, we ranked the clusters according to the magnitude of this difference in favor of each ensemble and included enough clusters to account for at least 80% of the cumulative population difference in the corresponding direction. This gave us clusters 19, 8, 16, 12, 3, 5, and 15 for SOP-multi-*π* and clusters 13, 14, 1, 11, and 7 for ABSINTH. The clusters were selected before examining their contact patterns.

Representative structures were identified from pairwise C*α* RMSDs after optimal rotational and translational superposition. An unweighted medoid was defined as the structure with the smallest mean RMSD to all other members of its cluster, while the reweighted medoid minimized the corresponding MaxEnt-weighted mean RMSD. We illustrated the weighted medoids of the three clusters showing the largest population difference in favor of each ensemble. Within-cluster and between-cluster C*α* RMSD distributions were subsequently calculated to assess how sharply these conformational regions were separated. Each distinct pair of conformations was weighted by the product of their respective MaxEnt weights, and the within-cluster and between-cluster distributions were normalized separately. We also examined the distributions of *R_g_* and C*α* RMSD from the corresponding medoid for each selected cluster before and after reweighting. These distributions were summarized using their medians and 10th-90th percentiles.

Residue-residue contacts were analyzed for A1-LCD using the closest heavy-atom distance between each residue pair. Two residues were considered in contact when this distance was *≤* 0.45 nm. Pairs separated by fewer than three positions along the sequence were excluded, and contacts were calculated without periodic wrapping. This gave us 8778 unique residue pairs for the 135-residue construct. For weighted analyses, the MaxEnt weights were renormalized within the conformational region being examined before contact probabilities were calculated.

We examined both the same regions sampled by the two ensembles and the sets of clusters preferentially populated by each ensemble. Contact differences were summarized at the level of individual residue pairs, the number of contacts formed by each residue, sequence separation, and the chemical identities of the residues forming contacts. Sequence separations were grouped into *|i − j|* = 3-4, 5-9, 10-19, and *≥* 20. To obtain the expected number of contacts belonging to a given group, we summed the contact probabilities of all eligible residue pairs within that group. We further examined contacts formed by aromatic residues (Phe, Tyr, and Trp) with aromatic (Phe, Tyr, and Trp), polar (Ser, Thr, Asn, and Gln), basic (Arg, Lys, and His), acidic (Asp and Glu), hydrophobic (Ala, Val, Leu, Ile, Met, and Cys), glycine, and proline residues. These contacts were examined separately at minimum sequence separations of 10 and 20 residues. The classification was based on the identities of the residues forming contacts rather than the nature or energy of the underlying interactions. To examine the variation in the estimated contact probabilities, weighted bootstrap resampling was performed for the two selected populations. For each comparison, 500 conformations were drawn with replacement from each population according to their normalized MaxEnt weights. We generated 300 bootstrap replicates with a fixed random seed of 2026. The resampling interval was defined by the 2.5th and 97.5th percentiles of the differences obtained from these replicates. We separately examined the residue pairs for which this interval excluded zero. The residue-level, sequence-separation, and aromatic-contact summaries, however, were calculated using all eligible residue pairs rather than only those whose intervals excluded zero. These intervals describe the variation obtained upon resampling the weighted populations and do not account for correlations between successive frames, uncertainty in the MaxEnt weights, or multiple comparisons.

To identify the parts of the chain showing the largest differences in contacts, we divided the sequence into overlapping segments of ten residues, moving one residue at a time along the chain. We compared all pairs of segments for which the minimum sequence separation between their constituent residues was at least ten residues. This gave us 5778 unique segment pairs. For each segment pair, we calculated the expected number of contacts by summing the contact probabilities of the 100 constituent residue pairs. Differences between the two populations were calculated by subtracting the values obtained for ABSINTH from those obtained for SOP-multi-*π*.

To examine whether the differences in contacts could be accounted for by differences in chain dimensions, we matched the *R_g_* distributions of the two selected populations. We divided the sampled range of *R_g_* into bins of width 0.10 nm and calculated the probability of each bin using the independently obtained MaxEnt weights. We retained only those bins containing at least ten conformations with non-zero weights and an effective sample size of at least five in each population. For weights normalized within a bin, the effective sample size was calculated as 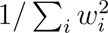. Each retained bin was assigned the smaller of its probabilities in the two populations, and these probabilities were subsequently normalized to sum to unity. The relative weights of the conformations within each bin were preserved. This gave the two populations identical probabilities across the retained *R_g_* bins. We also examined the effect of using bin widths of 0.05 and 0.20 nm.

We followed the same procedure to match the cluster populations, using cluster membership instead of *R_g_* bins, and to match both distributions simultaneously, using groups of conformations belonging to the same cluster and *R_g_* bin. Since the two sets of clusters selected above are mutually exclusive, simultaneous matching of *R_g_* and cluster populations was performed using the full SOP-multi-*π* and ABSINTH ensembles. We also repeated the comparison separately within each of the two sets of clusters, using conformations from both ensembles belonging to that set. The shared probability mass was calculated as the sum of the smaller probabilities of the two ensembles across the retained groups before renormalization. To assess how closely the populations matched, we compared their mean *R_g_*, the Kolmogorov-Smirnov distance between their *R_g_* distributions, and the total variation distance between their cluster populations. We also calculated the number of conformations retained and the effective sample size of each population after matching. The effective sample size in this analysis measures the extent to which the weights are concentrated among the retained conformations and does not account for their temporal correlations.

For the selected pairs of segments, we calculated the fraction of each population forming at least one intersegment contact after matching their *R_g_* distributions. We also examined the distribution of the number of contacts among only those conformations that formed contacts between the corresponding segments. To illustrate the differences in the arrangement of the segments, we selected individual conformations with similar *R_g_* values but different numbers of intersegment contacts. For positions 20-29 and 50-59, the illustrated SOP-multi-*π* conformation was selected to represent the median number of contacts among conformations forming at least one contact, whereas the illustrated ABSINTH conformation represents the contact-free median of the population. Residue positions refer to the 135-residue construct throughout the analysis.

## Results and Discussion

### The REHT atomistic ensembles miss part of the global conformational landscape

The REHT atomistic ensembles expose the practical problem that motivated us to broaden the prior. For A1-LCD, the *R_g_* distribution is concentrated around a compact basin near 1.5 nm, with only a small tail extending toward larger dimensions, placing most of the trajectory well below the experimental *R_g_* of approximately 2.6 nm (Figure S1). The dimensionless Kratky profile points in the same direction (Figure 2). Simulation and experiment approach one another in the low-*q* region, but the agreement deteriorates as *qR_g_* increases: the simulated profile falls away earlier, whereas the experimental data retain a broader response. The REHT trajectory contains substantial atomistic structural detail, yet its global conformational distribution does not extend far enough into the regions with extended conformations as observed in the scattering experiment.

A similar line of evidence appears for *α*S. Its simulated dimensionless Kratky profile also departs from experiment over a substantial portion of the measured range, indicating that the atomistic ensemble does not reproduce the full distribution of chain dimensions and shapes observed experimentally. Also, the *R_g_* distribution indicates that *α*S predominantly explores collapsed conformations. However, the discrepancy between simulation and experimental ensembles of *α*S is not as far removed from each other as that of A1-LCD. A possible explanation could be the difference in the force field used for each protein. The a99SB-disp force field was used for *α*S, which is known to be a better force field for IDPs^4^ than the CHARMM36m force field, which was used for A1-LCD. In both proteins, enhanced sampling improves exploration within the underlying atomistic model (force field), but the accessible ensemble remains shaped by the force field’s thermodynamic preferences. Conformations that are strongly disfavored can remain sparsely populated even when the trajectory itself is extensively sampled. This is clearly evident from the discrepancy between experimental and simulation SAXS profiles for A1-LCD and *α*S REHT atomistic ensembles. Although A1-LCD was simulated for much longer than *α*S (1000 vs 100 ns/replica), the deviation from the experimental profile is much worse, highlighting the importance of force field bias (Bottleneck 2 in Figure 1).

This led us to explore whether coarse-grained models could supply some of the missing conformational breadth. For A1-LCD, the three CG descriptions span markedly different global dimensions. Mpipi samples a mean *R_g_* of approximately 2.46 nm and a mean *R_ee_* of 5.59 nm (Figure S2). SOP-IDP produces a more expanded ensemble, with corresponding means of approximately 3.20 nm and 7.80 nm (Figure S2), whereas SOP-multi-*π* gives a mean *R_g_* of approximately 2.60 nm, close to the experimental estimate, together with a mean *R_ee_* of about 6.17 nm (Figure S2). Their scattering profiles are likewise distinct (Figure S4b). On the other hand, for *α*S, all three CG models yield a similar ensemble, with minor differences in cluster populations across the conformational landscape of *α*S. Mpipi samples a mean *R_g_* of approximately 3.73 nm and a mean *R_ee_* of 8.97 nm (Figure S3). Both SOP models are slightly closer to the experimental *R_g_* of 3.55 nm.^21^ SOP-IDP and SOP-multi-*π* models produced ensembles with mean *R_g_*of approximately 3.59 nm and 3.62 nm, respectively (Figure S3). Since these CG models produce ensembles that explore different regions of conformational space (in the case of A1-LCD) and have distinct local populations (in the case of *α*S), it would be advantageous to combine them to ensure adequate coverage of each protein’s conformational landscape.

The shared t-SNE projections (along with the reference atomistic ensembles) make this complementarity more visible. As mentioned above, the ABSINTH A1-LCD trajectory^17^ and the 73-*µ*s *α*S trajectory from the D.E.Shaw group^4^ were used as reference atomistic ensembles for A1-LCD and *α*S, respectively. For A1-LCD, the ABSINTH trajectory occupies an uneven and comparatively restricted portion of the common map, leaving a conspicuously sparse region that is more extensively populated by the CG ensembles (Figure 4). Mpipi and SOP-IDP extend into this region, while SOP-multi-*π* populate much of it densely. Because all four trajectories are displayed in the same low-dimensional representation, the difference reflects a genuine change in conformational coverage rather than a comparison between independently constructed projections. The *α*-synuclein map reveals a similar pattern (Figure 5). The reference trajectory occupies a highly uneven distribution, with dense populations concentrated in particular parts of the map and considerably weaker coverage elsewhere. The three CG ensembles are more evenly distributed across the shared representation. Mpipi, SOP-IDP, and SOP-multi-*π* overlap substantially with one another, yet none reproduces exactly the same occupancy pattern. In particular, broad regions toward lower t-SNE1 and lower t-SNE2 values that are only sparsely represented by the a99SB-disp reference trajectory are extensively sampled by the CG trajectories. The same qualitative message emerges for both proteins: coarse-graining opens access to conformational neighborhoods that the corresponding atomistic reference trajectory samples only weakly.

**Figure 4:**
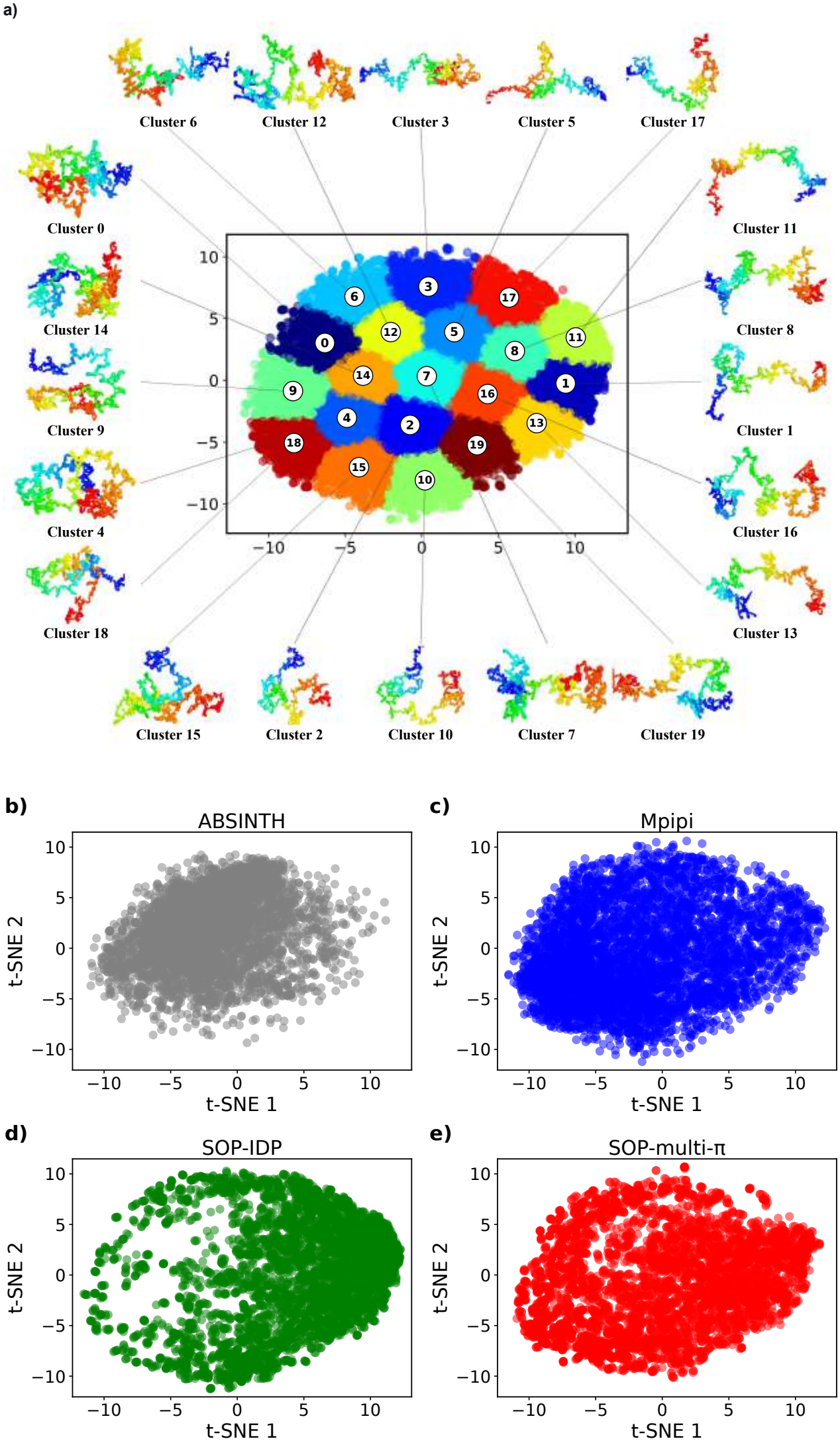
(a) Shared t-SNE representation of conformations sampled by ABSINTH, Mpipi, SOP-IDP, and SOP-multi-*π*, divided into 20 K-means clusters. The surrounding structures are the nearest sampled conformations to each cluster centroid in t-SNE space, reconstructed using PULCHRA. Panels (b–e) show the conformational distributions sampled by the individual models, respectively. The atomistic reference samples a comparatively restricted region, whereas the CG ensembles explore additional conformational regions. The t-SNE projection illustrates qualitative conformational coverage rather than quantitative structural distances.

**Figure 5:**
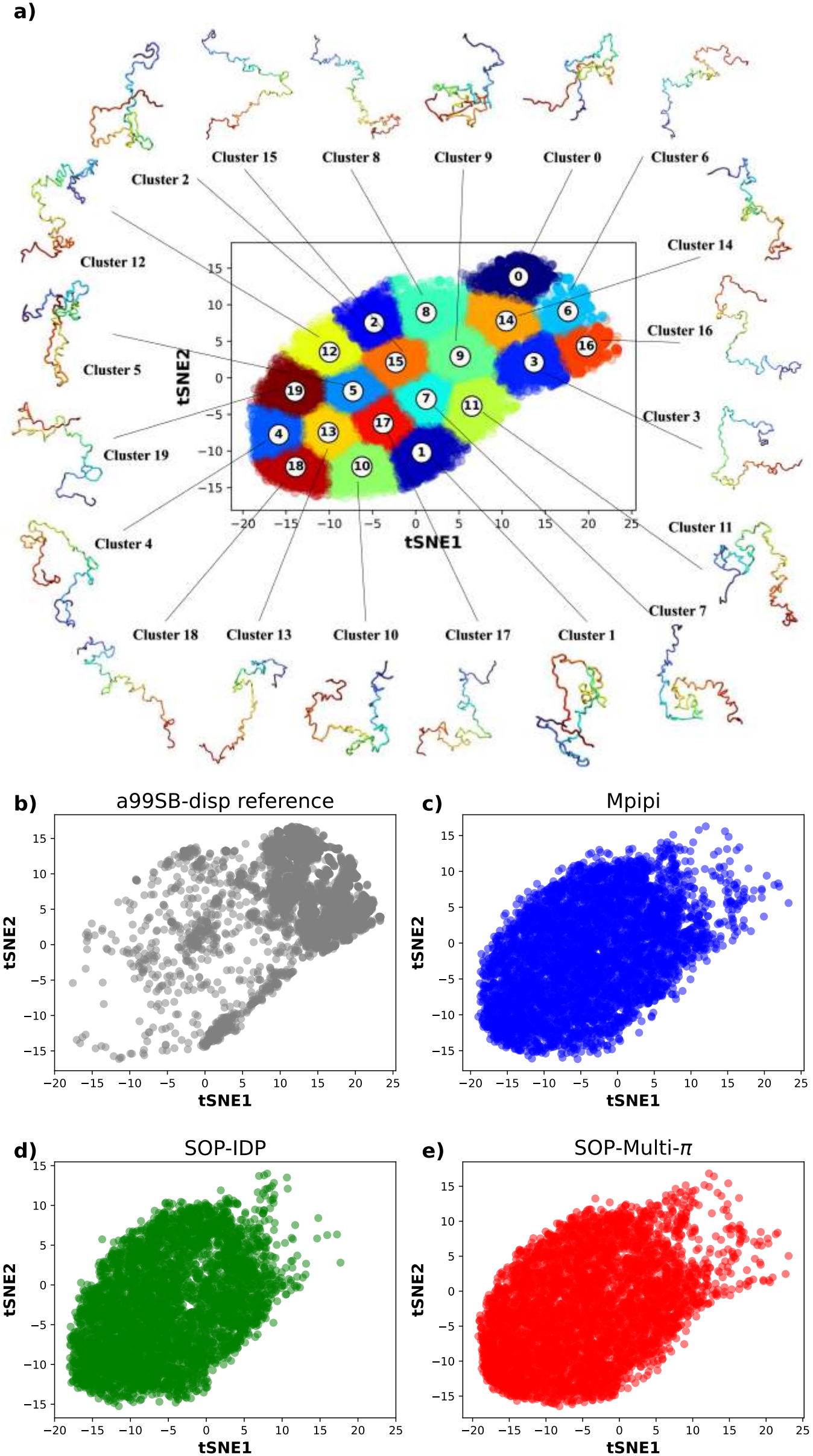
(a) Shared t-SNE representation of conformations sampled by the a99SB-disp reference, Mpipi, SOP-IDP, and SOP-multi-*π*, divided into 20 K-means clusters. The surrounding structures (shown in tube representation) are the nearest sampled conformations to each cluster centroid in t-SNE space. Panels (b–e) show the conformational distributions sampled by the individual models, respectively. The reference atomistic ensemble exhibits strongly nonuniform coverage of the common map, whereas the three CG models populate broader and mostly overlapping conformational regions.

We next wanted to know whether this additional coverage would survive the return to atomic resolution. For SOP-IDP and SOP-multi-*π*, 1000 conformations were selected at random from each SOP-based CG trajectory, backmapped, and used as starting structures for short all-atom simulations. We then repeated the t-SNE analysis using these atomistic trajectories together with the reference atomistic ensemble. For A1-LCD, the comparison contains the ABSINTH ensemble together with the SOP-IDP- and SOP-multi-*π*-derived all-atom trajectories; for *α*-synuclein, the corresponding comparison contains the 73-*µ*s a99SB-disp reference trajectory together with the two SOP-derived trajectories. Mpipi is absent from this second analysis because no backmapped all-atom trajectory was generated from that ensemble. Importantly, the qualitative separation seen at the CG level is retained after backmapping and atomistic propagation (Figures S5 and S6). The SOP-derived trajectories continue to populate regions of the common conformational representation that are comparatively weakly occupied by the original atomistic ensembles. Backmapping and subsequent all-atom relaxation provide the conformational pool used for the experimental reweighting described below.

An important aspect to note is that both sets of t-SNE maps are qualitative views of conformational occupancy. t-SNE does not preserve global distances faithfully. Hence, separation along its axes should not be interpreted as a quantitative measure of structural dissimilarity. What is informative here is the pattern of coverage. At both the CG stage and, subsequently, after backmapping and all-atom simulation, the different models populate the common conformational landscape in distinct but overlapping ways. This complementary sampling enlarges the scope of candidate conformations available for experimental refinement and provides the structural basis for the hybrid-prior strategy.

### Experimental reweighting reshapes the sampled ensembles

With the atomistic ensembles in hand, we next examined how their conformational populations respond to maximum-entropy reweighting against experimental data. Figures 6 and 7 show this redistribution at two complementary levels. The upper two rows in both figures follow the conformational landscape in the common t-SNE representation before and after reweighting, while the lower row shows the corresponding cluster populations, with clusters ordered by their mean *R_g_*. Together, these views let us follow how experimental information shifts probability across conformations that were already present in each trajectory.

**Figure 6:**
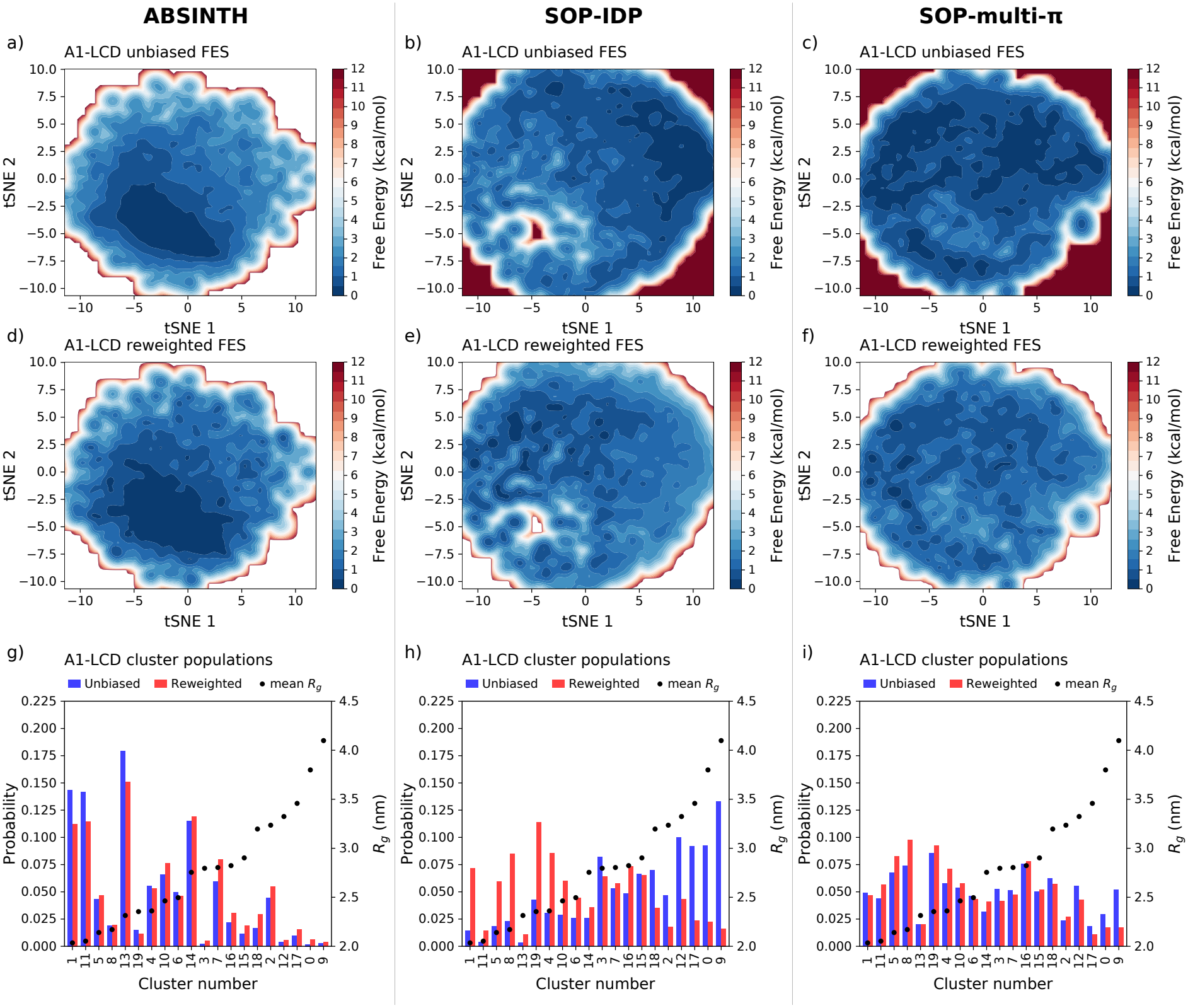
Experimental reweighting of the three source-derived atomistic ensembles of A1-LCD. (a-c) Projected conformational landscapes obtained from the unweighted ABSINTH, SOP-IDP, and SOP-multi-*π* trajectories. (d-f) The corresponding landscapes after maximum-entropy reweighting. (g-i) Cluster populations before and after reweighting, with clusters ordered by their associated mean *R_g_* (black points). Reweighting produces only modest global changes in ABSINTH, a pronounced redistribution toward lower-*R_g_* regions in the SOP-IDP-derived ensemble, and a more moderate response in the SOP-multi-*π*-derived ensemble.

**Figure 7:**
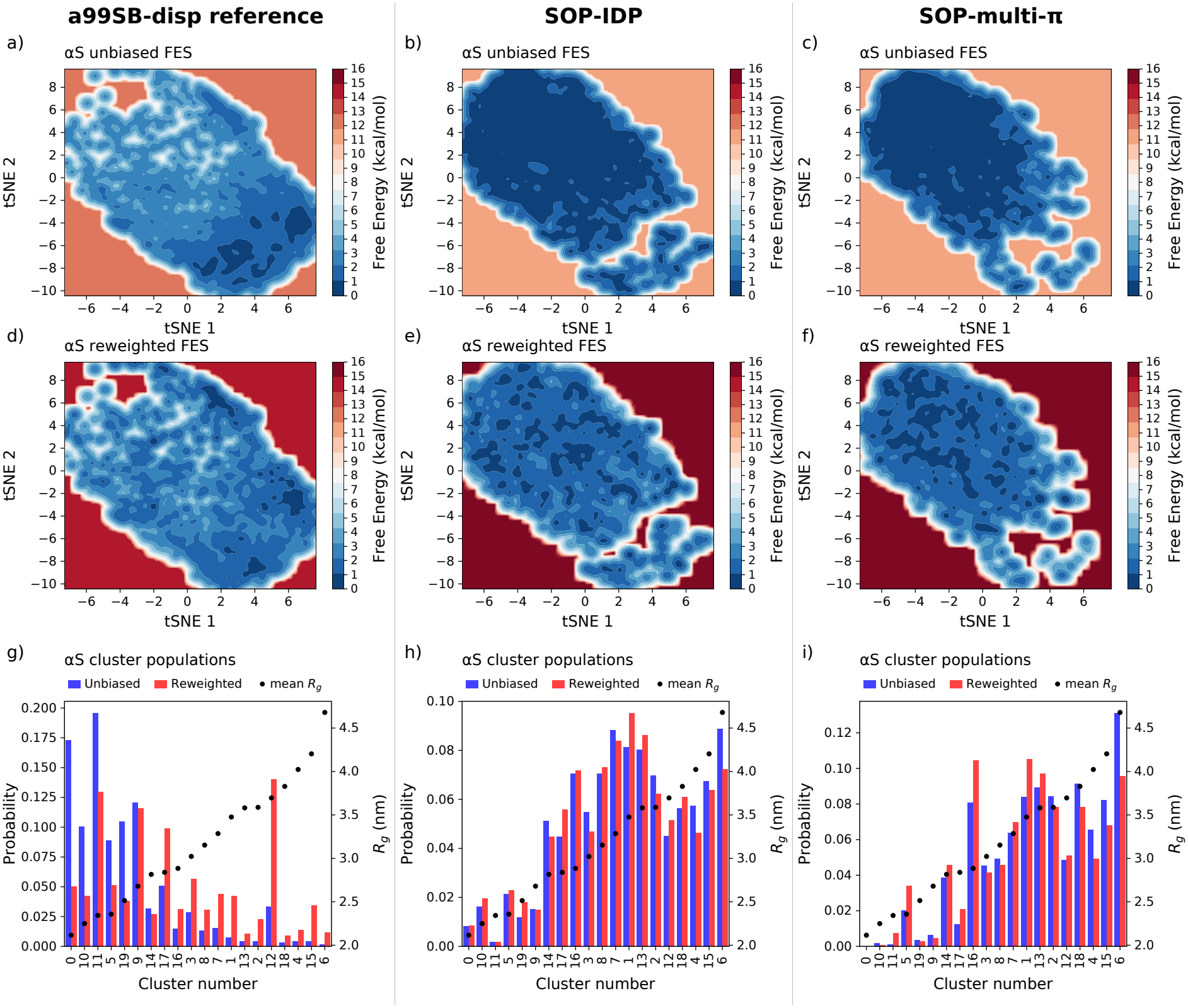
Experimental reweighting of the three source-derived atomistic ensembles of *α*-synuclein. (a-c) Projected conformational landscapes obtained from the unweighted a99SB-disp, SOP-IDP, and SOP-multi-*π* trajectories. (d-f) The corresponding landscapes after maximum-entropy reweighting. (g-i) Cluster populations before and after reweighting, with clusters ordered by their associated mean *R_g_* (black points). The a99SB-disp reference ensemble undergoes the strongest redistribution toward larger-*R_g_* conformational regions, whereas the two SOP-derived ensembles show more moderate population adjustments.

For A1-LCD, the three ensembles respond quite differently (Figure 6). The ABSINTH landscape changes relatively little (Figure 6 a and d). Its major populated regions remain in much the same places, although their relative weights are adjusted. The effect is much stronger for SOP-IDP(Figure 6 b and e). Several regions lose population after reweighting, while others become more prominent. The cluster populations show that much of this change favors conformations with smaller *R_g_*. SOP-multi-*π* also responds to the experimental restraints, although the overall shift is less pronounced (Figure 6 c and f). The unbiased and reweighted *R_g_* distributions and SAXS Kratky profiles corroborate these observations (Figure S7). The ABSINTH profile is only modestly altered by reweighting. In contrast, the broad high-*R_g_* population sampled by SOP-IDP is strongly reduced, pulling the ensemble toward smaller chain dimensions. SOP-multi-*π* shows a smaller shift in the same direction. Among the three A1-LCD ensembles, the SOP-IDP-derived trajectory requires the largest change in its global dimensions to accommodate the experimental data.

In *α*-synuclein the strongest response comes from the a99SB-disp reference trajectory (Figure 7 a and d). Before reweighting, a large fraction of its population lies in clusters associated with relatively small *R_g_*. Reweighting reduces the importance of several of these compact regions and increases the contribution from more expanded parts of the landscape. The change can be seen directly in both the t-SNE landscape and the cluster populations. For SOP-derived *α*S ensembles, their major populated regions remain broadly similar before and after reweighting, with smaller changes in the balance among clusters (Figure 7 b, e, c, and f). This is reflected in their *R_g_* distributions and SAXS Kratky profiles as well (Figure S8). The reference ensemble begins well below the experimental *R_g_* and shifts toward larger dimensions after reweighting. By comparison, the SOP-IDP distribution already lies close to the experimental value and changes very little. SOP-multi-*π* begins in a similarly relevant range and undergoes only a modest adjustment.

The contrast between the two proteins is useful. For A1-LCD, the largest global correction is a compaction of the initially expanded SOP-IDP-derived ensemble. For *α*-synuclein, the strongest change goes in the opposite direction: the compact reference ensemble is pushed toward more expanded conformations. The experimental restraints act according to what each starting ensemble already contains and where its populations are misplaced.

The cluster populations give a more resolved view of the same redistribution. Here, the clusters are arranged from smaller to larger mean *R_g_*, shown by the black points, while the bars report their populations before and after reweighting. This ordering lets us see whether the experimental restraints are simply shifting the ensemble along a global size coordinate or whether they are also changing the balance among conformational regions of similar dimensions.

For A1-LCD, the response is clearly source-dependent (Figure 6g-i). In the ABSINTH ensemble, most cluster populations change only moderately, although a few individual regions gain or lose appreciable weight. The redistribution is stronger for SOP-IDP. Several of the more highly populated expanded clusters lose probability, while clusters toward the lower-*R_g_* side of the distribution become more prominent. This indicates the contraction that becomes obvious in the full *R_g_* distribution. SOP-multi-*π* shows a different pattern again. Some clusters are substantially reweighted, but the changes are distributed across regions with rather similar mean *R_g_*.

The same comparison show a different direction of change for *α*-synuclein (Figure 7g-i). In the reference ensemble, clusters on the compact side lose a substantial fraction of their population after reweighting, while several regions at larger mean *R_g_* gain weight. The SOP-derived ensembles show smaller overall changes. Individual clusters are promoted or suppressed even where the global size distribution changes slightly. Thus, the experimental restraints are selecting among distinct parts of the conformational landscape rather than acting only through a uniform expansion or contraction of the chain.

We have obtained similar information from regular *R_g_* distributions upon reweighting (Figure S7 and S8). Overall, some of the strongest population shifts occur among clusters whose mean *R_g_* values are quite similar. In these cases, substantial redistribution within the conformational landscape produces only a modest change in the overall *R_g_* profile. For A1-LCD SOP-IDP and *α*S reference ensembles, the changes are large enough to appear clearly in the global size distribution. In the other ensembles, several cluster-level gains and losses partially balance one another along the *R_g_* coordinate. This suggests that these changes cannot be understood from mean *R_g_* alone, since clusters with similar global dimensions can respond quite differently to reweighting.

The following set of analyses focused on the conformational regions themselves. For A1-LCD, the population differences between the ABSINTH- and SOP-multi-*π*-derived ensembles gave us an opportunity to examine what distinguishes the regions favored by the two sources. For *α*-synuclein, we took a different route and tested how strongly the reweighted ensemble depends on individual clusters by removing them one at a time and repeating the reweighting.

### Similar chain dimensions emerge from different patterns of intra-chain contacts

To understand what distinguishes the conformational regions favored by ABSINTH and SOP-multi-*π*, we compared their separately reweighted populations across the common 20-cluster partition (Figure 8a). Clusters 19, 8, and 16 show the strongest preference for SOP-multi-*π*, whereas clusters 13, 14, and 1 are most strongly enriched in ABSINTH. Much of this preference is already apparent before reweighting, although the experimental restraints change its magnitude (Figure 6g,i). Rather than restricting our subsequent analysis to these six clusters, we included enough clusters to account for at least 80% of the population difference in favor of each source. This gave us seven clusters (19, 8, 16, 12, 3, 5, and 15) for SOP-multi-*π* and five clusters (13, 14, 1, 11, and 7) for ABSINTH.

**Figure 8:**
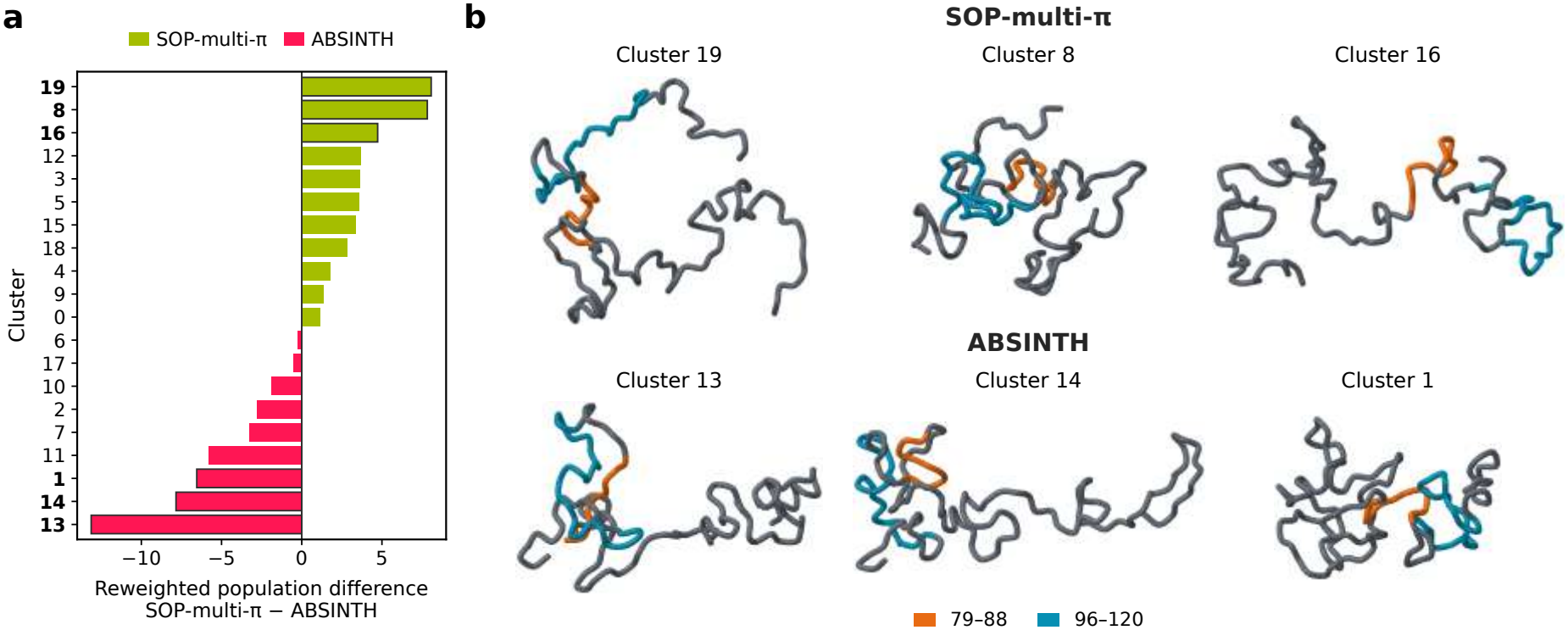
Differences in cluster populations between SOP-multi-π and ABSINTH for A1-LCD. (a) Difference in cluster populations after independent MaxEnt reweighting of the two ensembles, expressed in percentage points. Positive and negative values indicate higher populations in SOP-multi-*π* and ABSINTH, respectively. Outlined bars and bold cluster labels indicate the three most enriched clusters for each source. (b) Weighted medoid structures of clusters 19, 8, and 16 from SOP-multi-*π* and clusters 13, 14, and 1 from ABSINTH. Residues 79-88 and 96-120 are highlighted in orange and cyan, respectively. of intrachain organization. This raises a related question: how much does the final reweighted ensemble depend on having all of the source ensembles available? We addressed that by removing one source at a time and repeating the reweighting.

The cluster labels should not be mistaken for distinct structural states. For both SOP-multi-*π* and ABSINTH, the within-cluster and between-cluster C*α* RMSD distributions overlap considerably (Figure S9c,d). We examined representative structures without treating any single conformation as a complete description of its cluster. The six MaxEnt-weighted RMSD medoids in Figure 8b give a sense of this heterogeneity. What caught our attention in these structures was the way in which two parts of the chain, positions 79-88 and 96-120, approach one another. While the two segments are brought together in the illustrated ABSINTH medoids, their arrangement is more variable among the SOP-multi-*π* medoids.

We tested that difference across the reweighted source-preferred populations rather than relying on the medoids alone. We pooled the seven selected clusters for SOP-multi-*π* and the five for ABSINTH, and normalized the MaxEnt weights within each selected group. The contact-probability difference map (Figure 9a) reveals changes throughout the chain, including a clear intersegment signal involving positions 79-88 and 96-120. The expected number of contacts between these regions is 1.13 in the SOP-multi-*π*-enriched population and 11.28 in the ABSINTH-enriched population. Interestingly, when we extended this comparison to eligible pairs of ten-residue segments along the entire chain, the largest difference in favor of ABSINTH emerged from within this very region, between positions 79-88 and 103-112 (Figure S10b).

**Figure 9:**
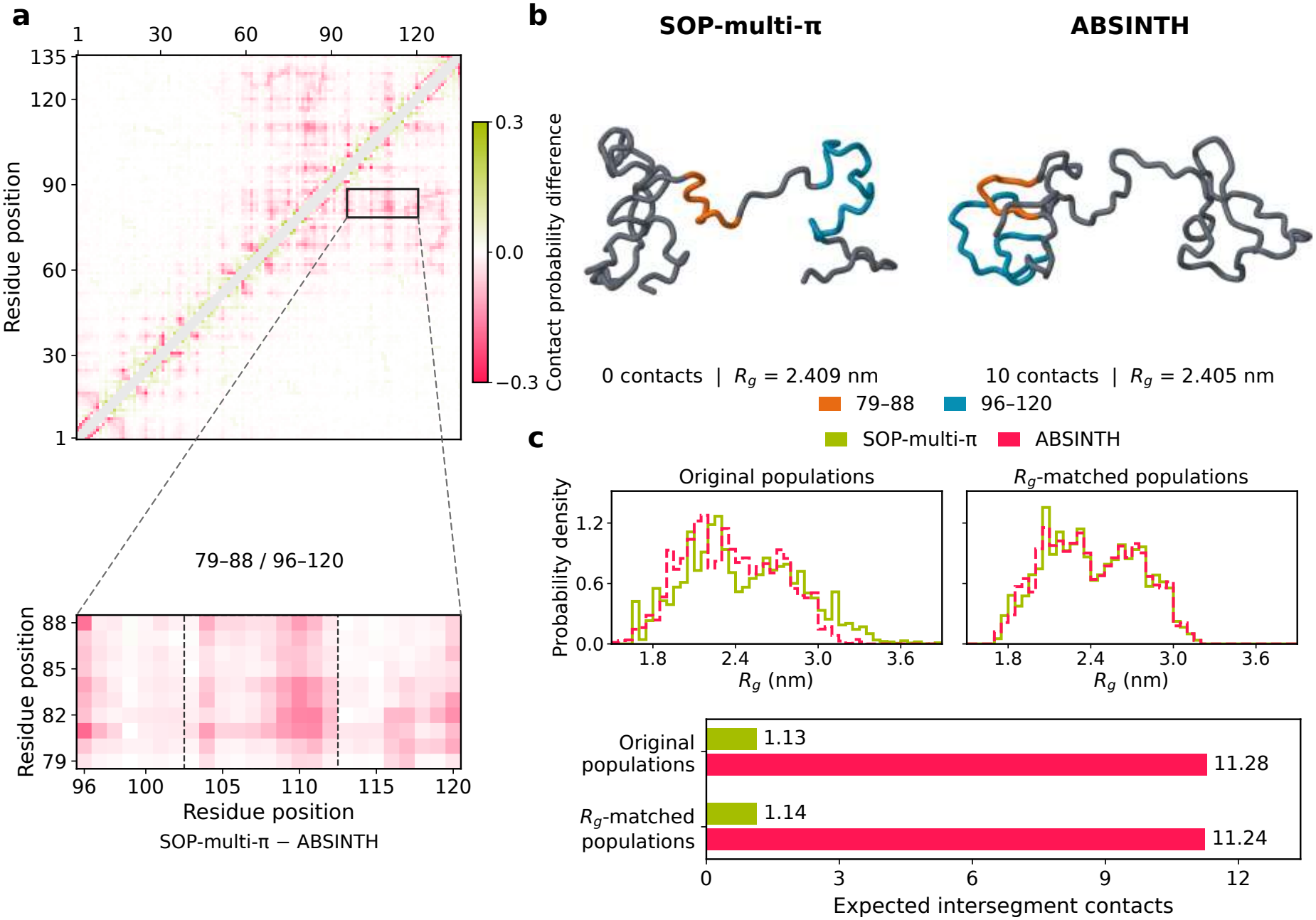
Differences in intrachain contact patterns between SOP-multi-π- and ABSINTH-enriched populations of A1-LCD. (a) Difference in residue-residue contact probabilities between the two reweighted populations. Green and pink indicate higher contact probabilities in SOP-multi-*π* and ABSINTH, respectively. The boxed region is enlarged below to show contacts between residues 79-88 and 96-120. The dashed vertical lines mark residues 103-112, where the difference in intersegment contacts is particularly pronounced. (b) Representative conformations with similar *R_g_* but different numbers of contacts between the two highlighted segments. Residues 79-88 and 96-120 are shown in orange and cyan, respectively. Residue pairs are considered to be in contact using a minimum heavy-atom distance cutoff of 0.45 nm. (c) Weighted *R_g_* distributions before and after matching the chain dimensions of the two populations (top), and the corresponding weighted mean numbers of intersegment contacts (bottom). The difference in contact numbers persists even after matching the *R_g_* distributions.

What is interesting is how the difference in contacts grows with increasing sequence separation. The two populations are barely distinguishable in the number of contacts between residues separated by three or four positions along the sequence (Figure S11a). As we move to residues farther apart along the sequence, the difference becomes increasingly apparent. Nearly 84% of the difference in the total number of contacts between the two populations comes from residue pairs separated by at least ten positions along the sequence. Long-range aromatic-aromatic and aromatic-polar contacts are more prevalent in the ABSINTH-enriched region, whereas aromatic-basic contacts show a smaller shift in the opposite direction (Figure S11b,d). The difference between the two populations lies largely in how distant parts of the chain come together.

The conformational snapshots in Figure 9b demonstrate what this difference can look like in individual conformations. The selected SOP-multi-*π* representative from cluster 15 has no contacts between the highlighted regions at the 4.5 Å heavy-atom cutoff, whereas the ABSINTH representative from cluster 13 has 10. Yet the two conformations have almost exactly the same *R_g_*. This is not very different from what we observe at the population level. The two source-preferred regions have mean reweighted *R_g_* values of approximately 2.45 and 2.37 nm for SOP-multi-*π* and ABSINTH, respectively, but differ much more strongly in their long-range contacts.

Would these differences disappear if the two populations had the same distribution of chain dimensions? We matched the *R_g_* distributions of the two populations and examined their contacts again (Figure 9c). Bringing the two *R_g_* distributions into close agreement does remarkably little to alter the difference in contacts between positions 79-88 and 96-120. The expected numbers of contacts between these segments are now 1.14 and 11.24 for SOP-multi-*π* and ABSINTH, respectively. This holds true beyond the two segments as well. Across the entire chain, nearly 98% of the original difference in the number of contacts between residues separated by at least 20 positions persists after matching the *R_g_* distributions. Within the shorter segments identified above (positions 79-88 and 103-112), 12.3% of the matched SOP-multi-*π*-enriched population forms at least one contact, compared to 69.3% of the matched ABSINTH-enriched population (Figure S13a). Neither arrangement is exclusive to one source. Rather, the sources differ markedly in how often these arrangements occur.

There is, however, another distinction between the two populations. By construction, they occupy different sets of clusters in the common conformational landscape. Could the difference in contacts simply be a consequence of this? To address this question, we returned to the full, independently reweighted ensembles of SOP-multi-*π* and ABSINTH and matched not only their *R_g_* distributions but also their cluster populations. Before matching, the ABSINTH ensemble had, on average, approximately 25 more contacts between residues separated by at least 20 positions along the sequence than the SOP-multi-*π* ensemble. Even after matching both distributions, the difference was still approximately 23 contacts (Figure S12a). Much of the difference in the aromatic contacts is also retained (Figure S12c). The two ensembles share only 42% of their probability mass across the regions retained for matching (Figure S12d). What is interesting, however, is that even within this shared part of the conformational landscape, the two sources differ in the way their chains are organized.

The greater abundance of long-range contacts in ABSINTH should not, however, give the impression that all parts of the chain are more closely associated in this ensemble. In our comparison of ten-residue segments, the largest difference in favor of SOP-multi-*π* was found between positions 20-29 and 50-59 (Figure S10b). Even after matching the *R_g_* distributions, 16.9% of the SOP-multi-*π*-enriched population forms contacts between these segments, compared to 9.0% of the ABSINTH-enriched population (Figure S13a). Although neither population favors this arrangement particularly strongly, it is interesting to see that the source which forms fewer long-range contacts overall can nevertheless populate certain contact arrangements more readily (Figure S13c,d).

Thus, conformations with broadly similar global dimensions can retain different patterns of intrachain organization. This raises a related question: how much does the final reweighted ensemble depend on having all of the source ensembles available? We addressed that by removing one source at a time and repeating the reweighting.

### Removing a source reshapes the A1-LCD reweighted ensemble

Intuitively, removing one source never leaves the other two unchanged. In the complete three-source prior, the starting populations are nearly equal. Reweighting shifts roughly one-half of the total population toward ABSINTH, while SOP-IDP and SOP-multi-*π* each retain about one-quarter (Figure 10a). We were curious to see how the remaining ensembles would compensate for the loss of each of these sources.

**Figure 10:**
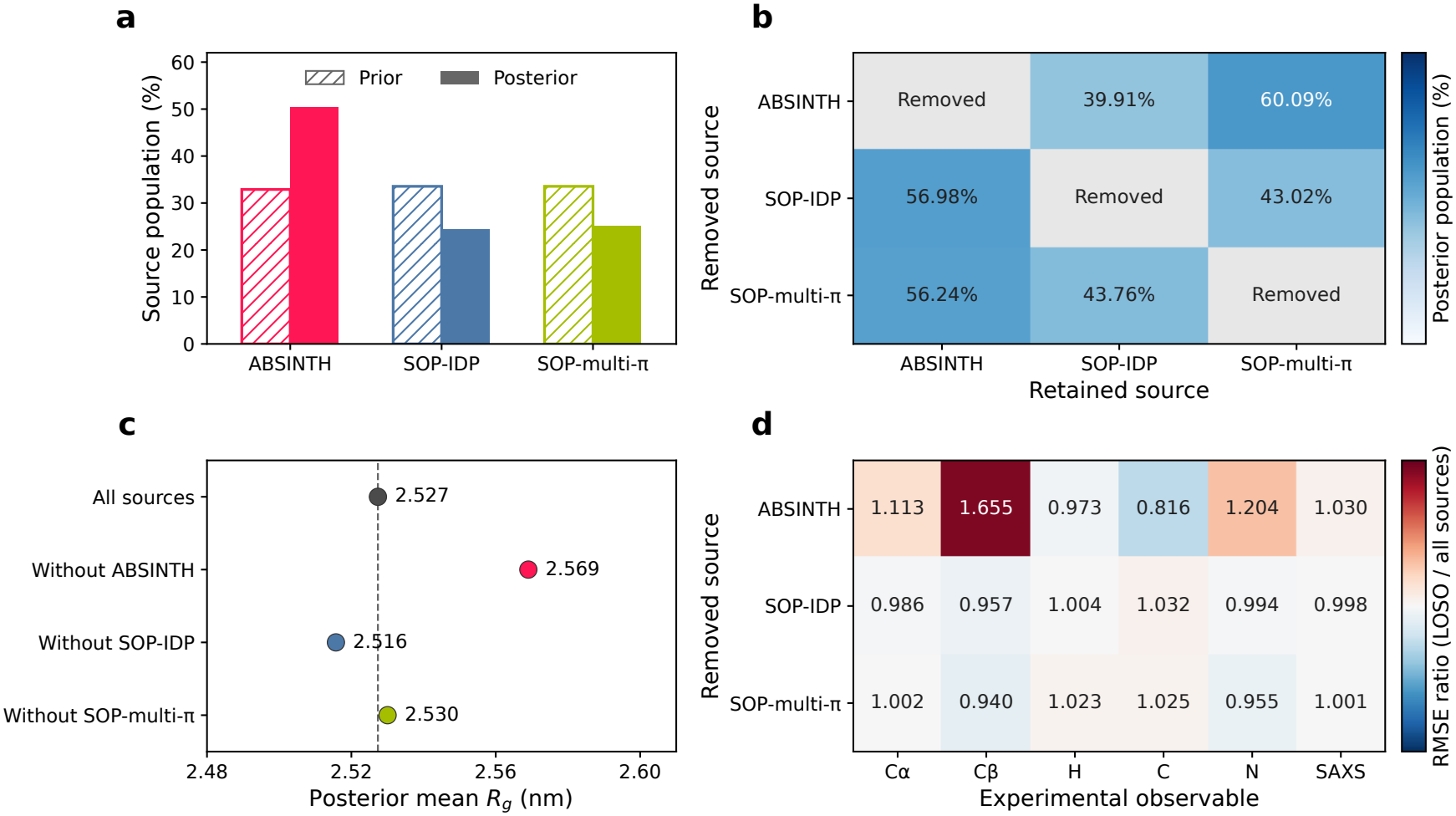
Effect of removing individual sources from the A1-LCD hybrid ensemble. (a) Population of each source before (hatched bars) and after (solid bars) MaxEnt reweighting of the complete hybrid ensemble. (b) Populations of the remaining sources after removing one source at a time and repeating the reweighting. (c) Weighted mean *R_g_* of the reweighted ensembles with and without each source. The dashed vertical line marks the mean *R_g_* obtained using all three sources. (d) Ratio of the root-mean-square error (RMSE) obtained after removing each source to that obtained using all three sources, shown separately for each experimental observable. Values greater than 1 indicate poorer agreement with experiment, while values smaller than 1 indicate improved agreement. Removing individual sources changes their relative populations considerably but has little effect on the mean *R_g_*. The removal of ABSINTH leads to the largest increase in error for several chemical shift observables.

Without ABSINTH, the population of SOP-IDP rises by about 63%, while SOP-multi-*π* increases by about 139% relative to their populations in the complete reweighted ensemble. Removing SOP-IDP produces a very different response: ABSINTH increases by about 13% and SOP-multi-*π* by about 71%. When SOP-multi-*π* is omitted, SOP-IDP increases by roughly 79% (Figure 10b).

The compensation is strongly asymmetric. Interestingly, despite these rather large changes in populations, the global dimensions of the reweighted ensembles are remarkably similar. The mean *R_g_* values obtained upon removing ABSINTH, SOP-IDP, and SOP-multi-*π* are 2.569, 2.516, and 2.530 nm, respectively, while that obtained using all three sources is 2.527 nm (Figure 10c). How well, then, do these ensembles reproduce the other experimental observables? In the absence of ABSINTH, the RMSE of the C*β* chemical shifts increases by about 66%, and those of the C*α* and N chemical shifts also increase, although the agreement with the C and H chemical shifts improves. The removal of either of the SOP-derived ensembles makes surprisingly little difference to the agreement with experiment (Figure 10d). What is particularly interesting about this exercise is that even with the information available to us from SAXS and several chemical shifts, we can arrive at quite different distributions of populations among the starting ensembles. As we saw in the preceding section, conformations supplied by different sources can have similar global dimensions and yet differ considerably in the way distant parts of the chain come together. The three source ensembles contribute distinct structural options to the inference, which is the practical advantage we sought by broadening the prior in the first place.

### Individual conformational regions contribute unequally to the *α*-synuclein reweighted ensembles

For *α*-synuclein, we examined the role of individual conformational regions using a leave-one-cluster-out (LOCO) analysis. The a99SB-disp reference trajectory, SOP-IDP-derived, and SOP-multi-*π*-derived atomistic trajectories were each partitioned into 20 clusters in the common t-SNE representation. Within each trajectory, one cluster was removed at a time, and the remaining conformations were reweighted again against the experimental restraints. Each LOCO calculation observes how well the rest of that trajectory can reorganize when one part of its conformational landscape is no longer available.

The response is not uniform across the landscape. Removing some clusters produces relatively small changes in the populations of the surviving regions, whereas removing others causes probability to be redistributed across several clusters. An example from the SOP-IDP-derived ensemble is shown in Figure 11a. When cluster 1 is excluded, several surviving clusters change their reweighting responses, including pronounced increases in several regions that had been less favored in the complete ensemble. The missing population is absorbed selectively rather than being spread evenly across the remaining conformations.

**Figure 11:**
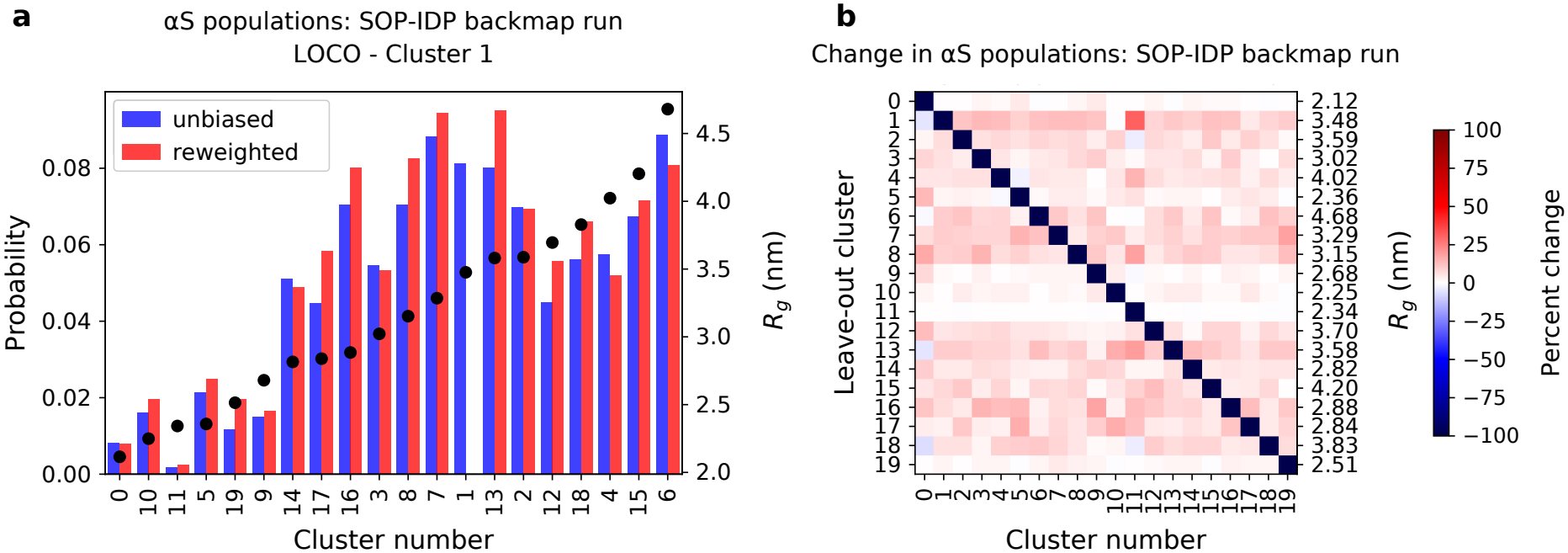
Leave-one-cluster-out analysis of the SOP-IDP-derived *α*-synuclein ensemble. (a) Cluster populations after removing cluster 1 and repeating the maximum-entropy reweighting. Blue and Red bars show the unweighted and reweighted populations of the surviving clusters, respectively, and black points report their mean *R_g_*. Removal of cluster 1 causes substantial redistribution across several remaining conformational regions. (b) Population response across all 20 LOCO calculations. Each row corresponds to the cluster omitted from the reweighting,

The full LOCO analysis of the SOP-IDP-derived atomistic ensemble (presented as a heatmap) makes this heterogeneity more apparent (Figure 11b). Each row corresponds to a separate calculation in which one cluster has been removed, while the columns report the response of the surviving clusters relative to their behavior in the complete ensemble. The diagonal is fixed at *−*100% because the omitted cluster is absent by construction. Away from the diagonal, the pattern varies strongly from one leave-out calculation to another. Some removals leave much of the population balance intact, while others trigger changes across a broad part of the conformational landscape. It is evident from Figure 11b that removing cluster 1 has a strong effect on the reweighting of other clusters. Conversely, removing clusters 0, 9, 10, 11, and 19 has a comparatively minimal effect on the reweighting of other clusters. These highly collapsed clusters (with low *R_g_*values as shown in Figure 11a) are the very clusters least populated by both SOP-derived ensembles and strongly populated by the reference ensemble. Such a poor response in the LOCO analysis for a given cluster emphasizes the poor agreement between the conformations in that cluster and the experimental observables. The same analysis was carried out independently for the a99SB-disp reference trajectory and for the SOP-multi-*π*-derived ensemble (Figure S14). The reference trajectory is informative in this regard because even removal of any individual cluster can lead to substantial redistribution among the remaining states. For example, excluding any cluster from the reference ensemble produces large changes in several surviving populations (Figure S14a). Thus, the magnitude of the LOCO response cannot be inferred simply from the population and each column reports the percentage change in the reweighting response of a surviving cluster relative to the complete ensemble. The diagonal is *−*100% by construction. The heterogeneous pattern shows that individual regions of the *α*-synuclein landscape contribute unequally to the experimentally refined ensemble. of the omitted region or from its mean *R_g_* or any one experimental observable. Rather, it is a combination of all these aspects. The LOCO analysis with the SOP-multi-*π*-derived ensemble yielded a similar profile as that of the SOP-IDP-derived ensemble with only minor population differences.

Taken together, the LOCO calculations reveal that different parts of the *α*S conformational landscape carry very different weight in the final reweighted ensemble. Some regions can disappear with little disturbance, whereas removing others causes the remaining populations to reorganize much more strongly. The refined ensemble relies on a selective subset of the conformational diversity available in the starting trajectories.

### What the hybrid prior changes about the reweighting problem

The focal point of these results is how the inference problem is posed. Starting from a narrow prior asks the experimental data to do two jobs at once: identify the correct populations and compensate for structures that were barely sampled in the first place. Reweighting is well suited to the first task. It has no mathematical mechanism for the second.

Broadening the prior with CG-derived conformations separates those tasks. The simulations first supply a wider menu of physically plausible structures. The experimental restraints can then decide how strongly those structures should contribute. For A1-LCD, this produces a posterior that retains substantial atomistic weight while also using CG-derived regions that were underrepresented in the all-atom ensemble. The contact analysis shows why that extra support matters. The regions preferentially populated by SOP-multi-*π* and ABSINTH differ considerably in their long-range contacts despite having similar global dimensions. Interestingly, much of this difference persists even when we match both the *R_g_* distributions and cluster populations of the two ensembles over the regions they have in common. In the case of *α*-synuclein, using the hybrid prior showcases a different utility altogether. Although all CG-derived ensembles sampled the full conformational landscape and matched the experimental observables quite well, the reweighting process subtly altered the populations of different conformations. However, the drastic reweighting observed with the reference ensemble clearly demonstrates what would happen if the prior has sampled the conformational space poorly - a small subset of conformations gets huge representation in the reweighted ensemble. This further emphasizes the necessity of using a hybrid prior approach to obtain conformations from multiple models.

There is also an important restraint on how far this conclusion should be taken. CG models have their own biases, and adding more sources does not automatically make a prior better. A hybrid prior becomes useful when the added structures expand relevant conformational support without introducing so much unrealistic material that reweighting becomes underdetermined. Effective ensemble size, source ablation, independent observables, and structural diagnostics remain essential. The prior should be broad yet physically defensible.

## Conclusions

Long intrinsically disordered proteins place challenging demands on ensemble modeling. Their structural behavior is spread over many weakly populated conformations, and the quality of an experimentally refined ensemble depends strongly on whether those conformations were sampled in the first place. In this work, we explored a hybrid strategy in which atomistic simulations were supplemented with conformational diversity generated by coarse-grained models, followed by backmapping, all-atom propagation, and maximum-entropy reweighting against experimental observables.

Both A1-LCD and *α*-synuclein illustrate why this additional sampling can matter. Their REHT atomistic ensembles leave parts of the broader conformational landscape only weakly represented. The CG models explore overlapping yet distinct regions, including conformations that are sparse in the corresponding REHT atomistic trajectories. Importantly, much of this additional coverage survives the return to atomic resolution. The backmapped SOP-derived trajectories retain conformational regions that remain poorly populated by the REHT atomistic ensembles, giving the subsequent reweighting a wider structural pool from which to draw.

The response to experimental reweighting is strongly dependent on the starting ensemble. For A1-LCD, the most pronounced global correction occurs in the initially expanded SOP-IDP-derived trajectory, which shifts toward more compact conformations. For *α*S, the largest change instead occurs in the compact reference ensemble, where reweighting increases the contribution of more expanded regions. At the cluster level, the redistribution is richer than these global shifts alone suggest. Conformational regions with similar mean *R_g_* can gain or lose population quite differently, showing that changes in overall chain dimensions capture only part of the refinement.

The protein-specific analyses then reveal how differently this conformational information is organized within the two ensembles. In A1-LCD, the regions preferentially populated by SOP-multi-*π* and ABSINTH remain structurally heterogeneous, yet they differ clearly in their long-range intrachain organization. The strongest contrasts appear in sequence-distant contacts and in several classes of aromatic contacts, while their difference in overall size is comparatively modest. Interestingly, much of this difference in contacts survives even when we match the chain dimensions and cluster populations of the two ensembles over the regions they have in common. The advantage of sampling with multiple models, therefore, is not merely that we gain access to different regions of conformational space, but that we also obtain different arrangements of the chain within regions sampled by more than one model. Removing entire source ensembles further shows that quite different distributions of the remaining populations can give rise to remarkably similar global dimensions, although the agreement with some experimental observables suffers upon removal of ABSINTH. For *α*-synuclein, the leave-one-cluster-out analysis reaches a similar idea from within individual trajectories. Some conformational regions can be removed with little disturbance, whereas the absence of others forces a much broader reorganization of the remaining ensemble.

Together, these results point to conformational coverage as a central part of experimental ensemble refinement. Maximum-entropy reweighting is most useful when the prior already contains a sufficiently broad and physically reasonable set of candidate structures. Coarse-grained sampling offers a practical route to expand that coverage, while subsequent all-atom relaxation restores the resolution at the secondary-structure level, which is needed for comparison with detailed experimental observables. The hybrid construction provides a way to combine the reach of coarse-grained exploration with the structural detail of atomistic simulation, leaving the experimental data to determine how strongly the sampled regions should contribute.

Beyond experimental reweighting, this approach may also have implications for generative models of disordered protein ensembles. Such models often learn from simulation-derived conformations, and the diversity represented in their training data can influence which structural regions they reproduce reliably. Hybrid datasets assembled from complementary sampling methods could offer a way to broaden that coverage, particularly for conformations that are poorly represented by a single simulation model. Whether this additional diversity improves the performance and generalizability of generative models remains to be tested. There are also clear limits to this strategy. Additional models bring their own biases, and a broader prior is useful only when the newly introduced conformations remain physically meaningful. The quality of the final ensemble must be judged through experimental agreement, effective ensemble size, sensitivity analyses, and observables that were not used directly during refinement. Within those constraints, our work suggest a practical direction for studying long IDPs whose conformational landscapes remain difficult to cover with a single simulation model: broaden the structural support first, return the candidate ensemble to atomistic resolution, and then allow experimental observables to reshape its populations.

## Acknowledgement

AS acknowledges financial support from the Indian Institute of Science (IISc) and the high-performance computing facility “Beagle”, which was set up with grants from the erstwhile IISc-DBT partnership program. IR, CN and SP thanks the Ministry of Education, Government of India, for the graduate fellowship. CN thanks the Prime Minister’s Research Fellowship Scheme (PMRF ID 0201905) for the graduate fellowship. AS acknowledges the FIST program sponsored by the Department of Science and Technology, India, that supports the MBU infrastructure. AS thanks the DBT National Network Project (NNP) grant (BT/PR40323/BTIS/137/78/2023), the Matrics grants (MTR/2023/001040) and the ARG grant (ANRF/ARG/2025/009141/LS) from ANRF, India. AS would also like to thank the Teams Science Grant from the DBT-Wellcome Trust India Alliance (Grant number: IA/TSG/21/1/600245).

## Author contributions

AS, IR and CM conceived and designed the project. IR and CN implemented the project. IR and CN generated and analysed data on hnRNPA1 and *α*-synuclein, respectively. SP generated all CG trajectories and provided them for analyses. AS supervised the study. IR prepared the first draft of the paper with help from CN. AS polished the draft.

## Data availability statement

Our code, models, and curated datasets are publicly available at the Zenodo repository https://doi.org/10.5281/zenodo.25246833.

## Supporting Information Available

The Supporting Information contains CG radius-of-gyration and end-to-end-distance distributions, SAXS comparisons, t-SNE representations, and unbiased and reweighted *R_g_*distributions and SAXS Kratky profiles for both A1-LCDand *α*-synuclein. Additionally, for A1-LCD, cluster-population analyses, RMSD analyses, residue-residue contact maps, aromatic-contact summaries, and sequence-separation analyses are provided. For *α*-synuclein, additional leave-one-cluster-out heatmaps are provided.

## Supporting Information

Additional methodological details associated with conformational analysis, reweighting, clustering, and structural characterization are provided below.

### Radius of gyration of the starting REHT ensembles

The starting atomistic ensembles of A1-LCD and *α*-synuclein (*α*S) were sampled using replica exchange with hybrid tempering (REHT), an enhanced-sampling approach described by Appadurai *et al.*^1^ Their corresponding radius-of-gyration (*R_g_*) distributions are shown in Figure S1.

For A1-LCD, the REHT ensemble is strongly concentrated around compact conformations, with most of the population lying well below the experimental *R_g_*. The distribution for *α*S is comparatively broader and samples a greater range of chain dimensions. However, its population lies predominantly below the experimental value. These differences are consistent with the discrepancies between the simulated and experimental dimensionless Kratky profiles presented in Figure 2 of the main text, and further indicate that the starting atomistic simulations incompletely represent the global conformational distributions of both proteins.

**Figure S1:**
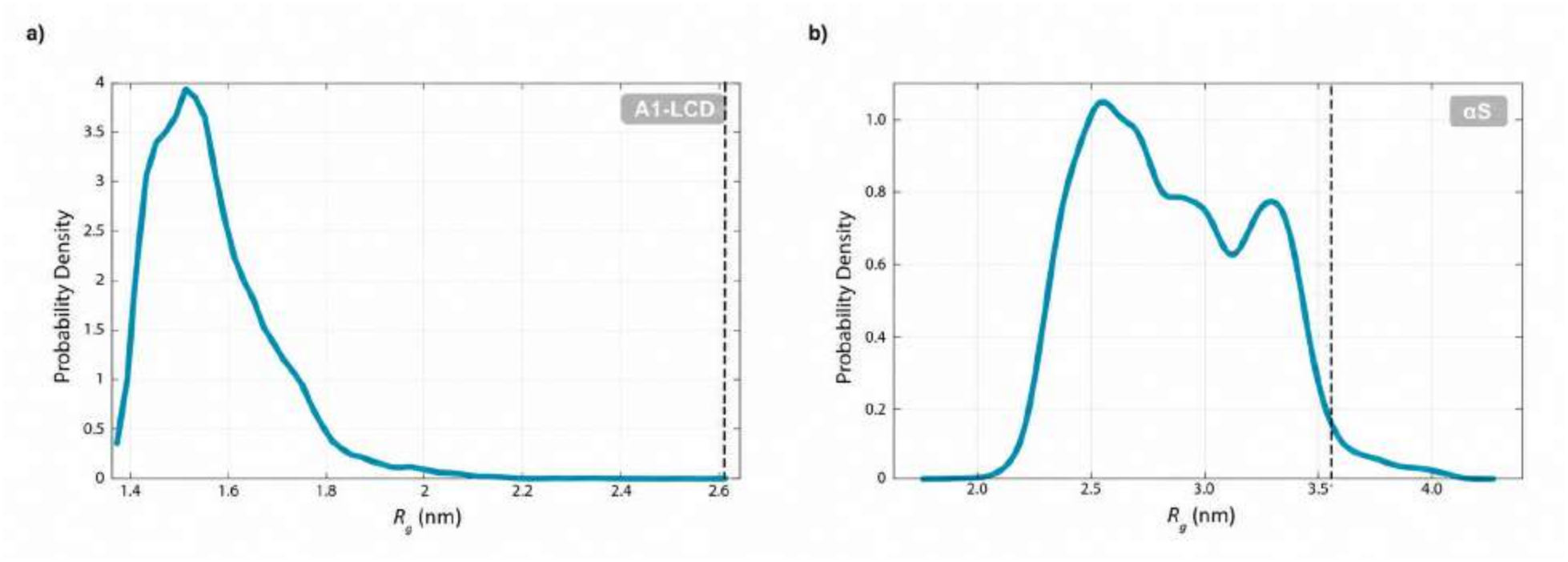
Radius-of-gyration (*R_g_*) distributions obtained from atomistic simulations using replica exchange with hybrid tempering (REHT).^1^ (a) A1-LCD and (b) *α*-synuclein. The blue curves represent the probability densities of *R_g_* sampled by the REHT simulations, while the vertical black dashed lines indicate the corresponding experimental values.

### Global Properties of the Coarse-Grained Ensembles

**Figure S2:**
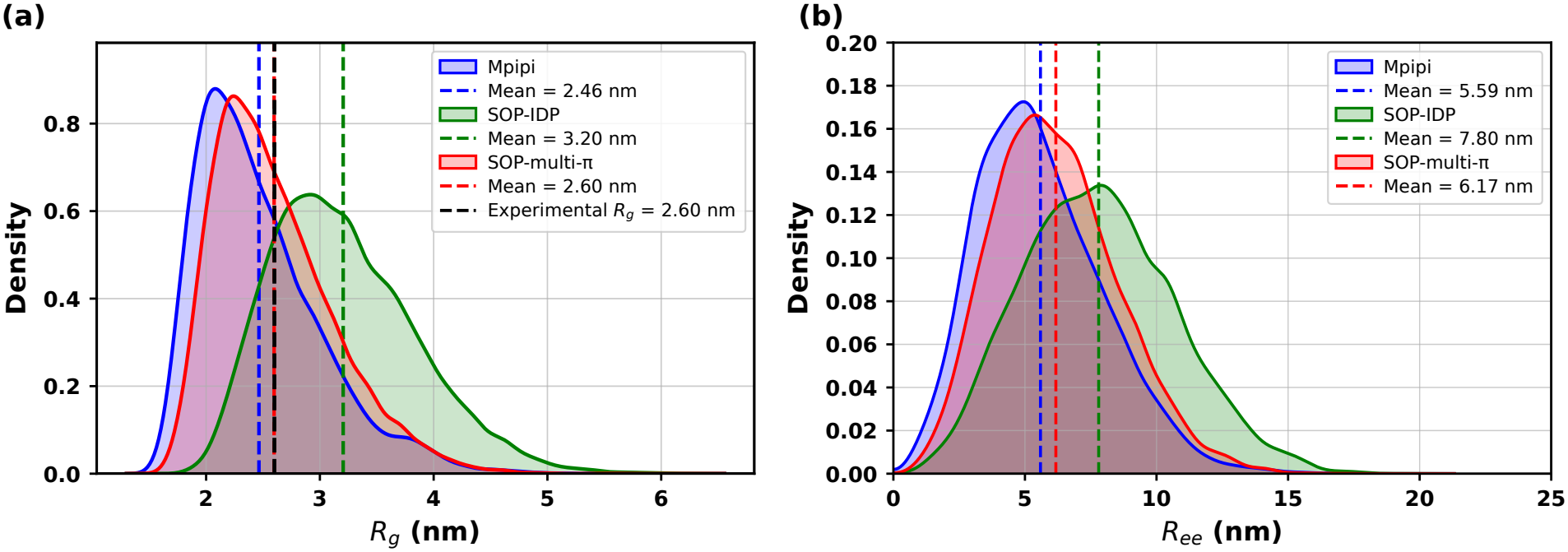
Distributions of (a) radius of gyration (*R_g_*) and (b) end-to-end distance (*R*_ee_) of A1-LCD sampled from coarse-grained simulations using Mpipi, SOP-IDP, and SOP-multi-*π*. Coloured dashed lines indicate the respective ensemble averages, while the black dashed line in (a) represents the experimental *R_g_* of 2.60 nm.

**Figure S3:**
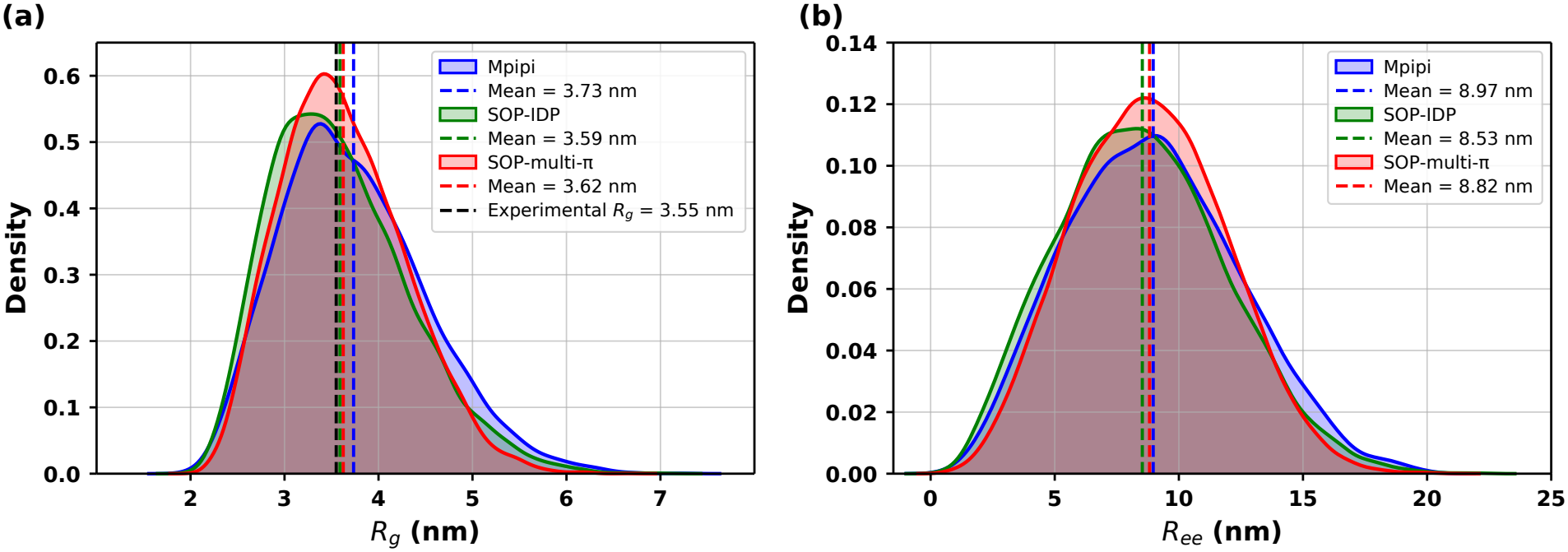
Distributions of (a) radius of gyration (*R_g_*) and (b) end-to-end distance (*R*_ee_) of *α*-synuclein sampled from coarse-grained simulations using Mpipi, SOP-IDP, and SOP-multi-*π*. Coloured dashed lines indicate the respective ensemble averages, while the black dashed line in (a) represents the experimental *R_g_* of 3.55 nm.^2^

Taken together, Figures S2-S4 show why the CG models are useful as complementary sources rather than interchangeable approximations. For instance, in the case of A1-LCD, mPipi is moderately expanded, SOP-IDP explores the largest global dimensions, and SOP-multi-*π* places its mean *R_g_* near the experimental estimate. The three ensembles therefore offer different starting populations for the hybrid prior.

**Figure S4:**
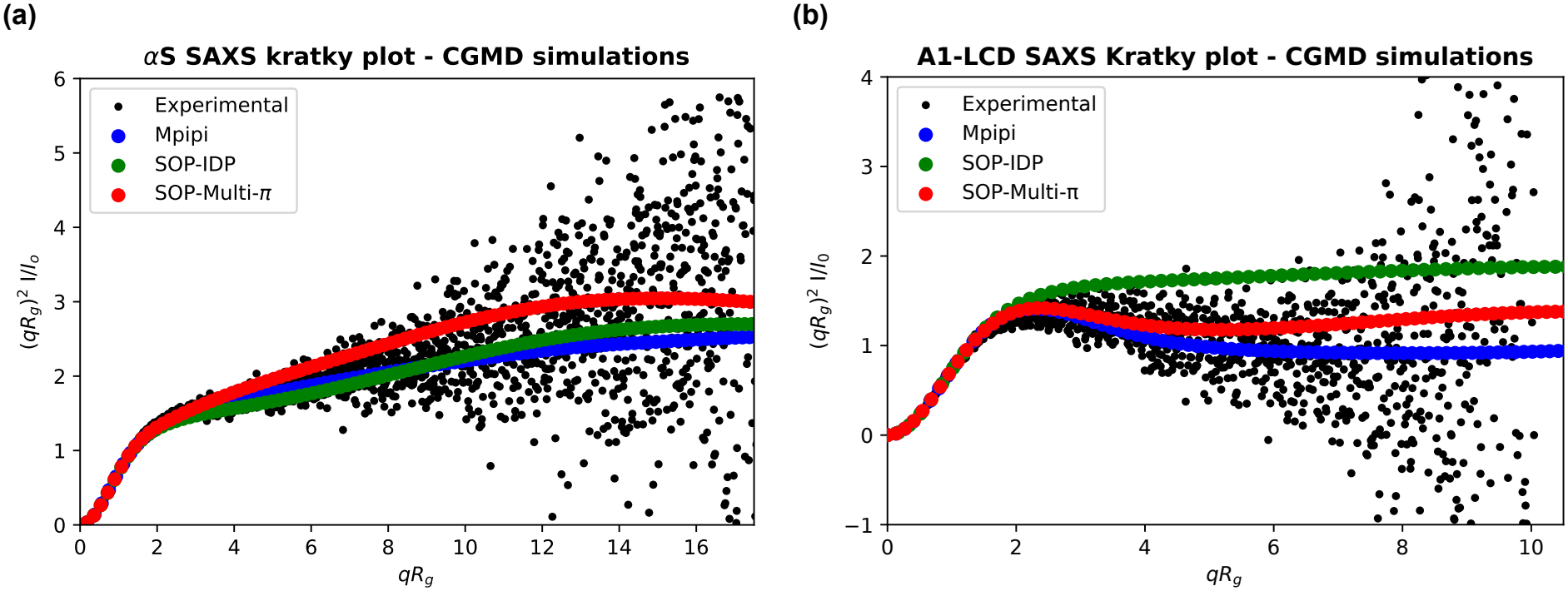
Dimensionless SAXS Kratky plots of (a) *α*-synuclein and (b) A1-LCD, comparing conformational ensembles sampled using the Mpipi, SOP-IDP, and SOP-Multi-*π* coarse-grained force fields with experimental SAXS data. For A1-LCD, Mpipi conformations that could not be successfully backmapped or yielded unreliable scattering profiles were excluded from the SAXS analysis.

### Shared t-SNE representations of atomistic simulations

**Figure S5:**
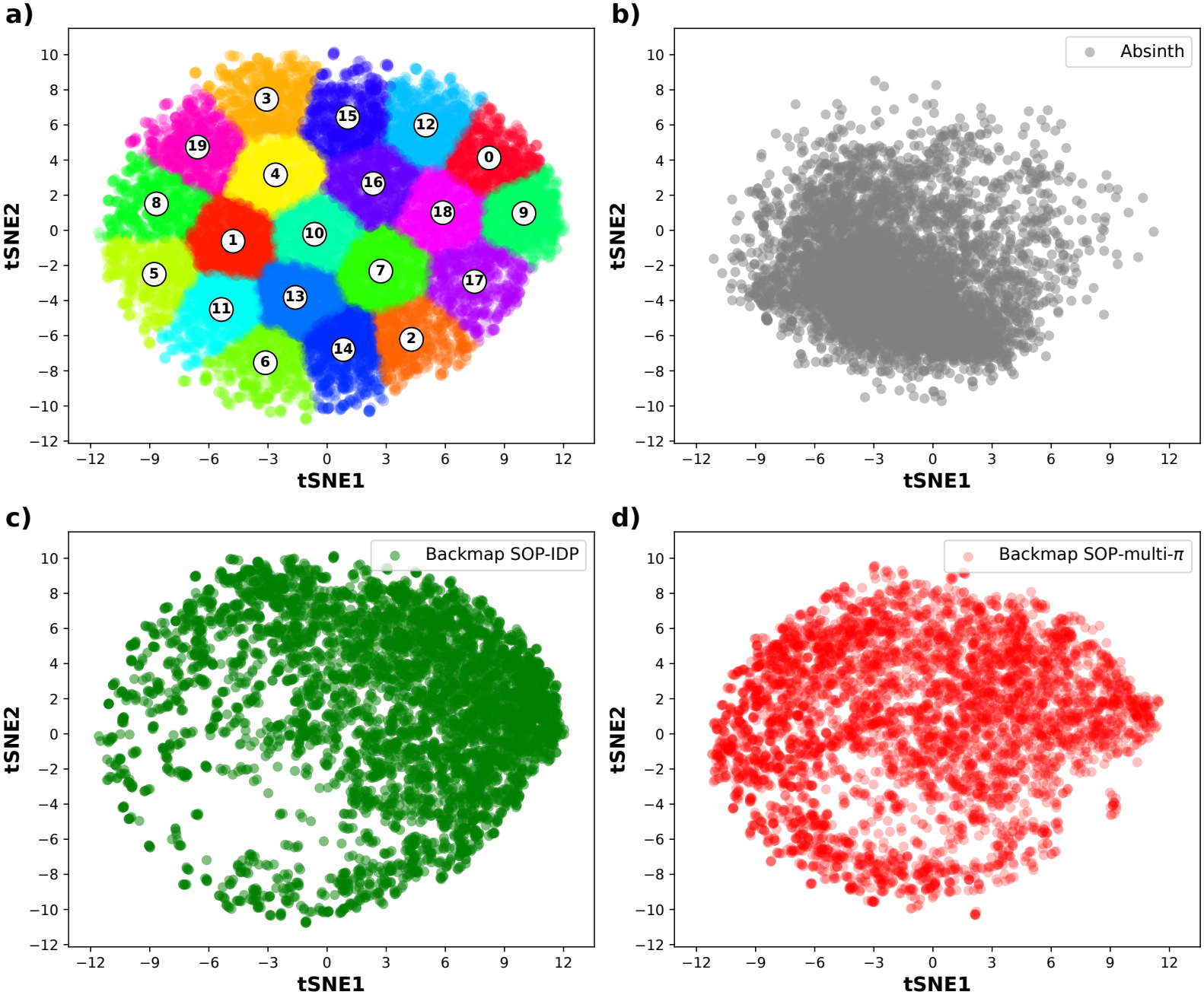
Shared t-SNE representation of A1-LCD conformations sampled by all atomistic trajectories. (a) Common t-SNE of the combined trajectory of the ABSINTH reference, SOP-IDP backmap, and SOP-multi-*π* backmap runs showing 20 clusters at a perplexity value of P=1000. Panels (b-d) show the conformational distributions sampled by the individual ensembles: (b) ABSINTH reference, (c) SOP-IDP backmap run, and (d) SOP-multi-*π* backmap run.

**Figure S6:**
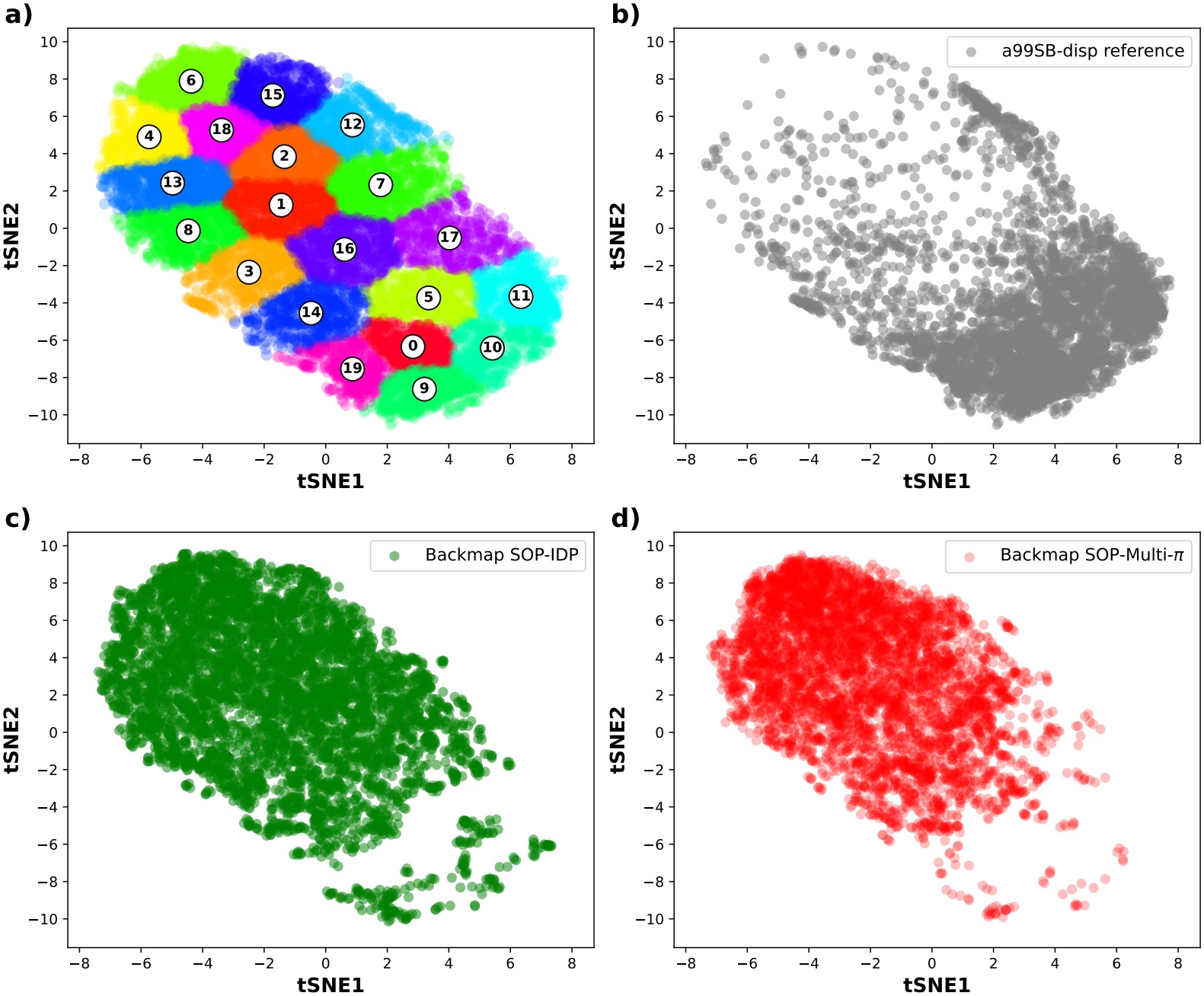
Shared t-SNE representation of *α*-synuclein conformations sampled by all atomistic trajectories. (a) Common t-SNE of the combined trajectory of the a99SB-disp reference trajectory, SOP-IDP backmap, and SOP-multi-*π* backmap runs showing 20 clusters at a perplexity value of P=1900. Panels (b-d) show the conformational distributions sampled by the individual ensembles: (b) a99SB-disp reference, (c) SOP-IDP backmap run, and (d) SOP-multi-*π* backmap run.

### Reweighted global properties from atomistic simulations

**Figure S7:**
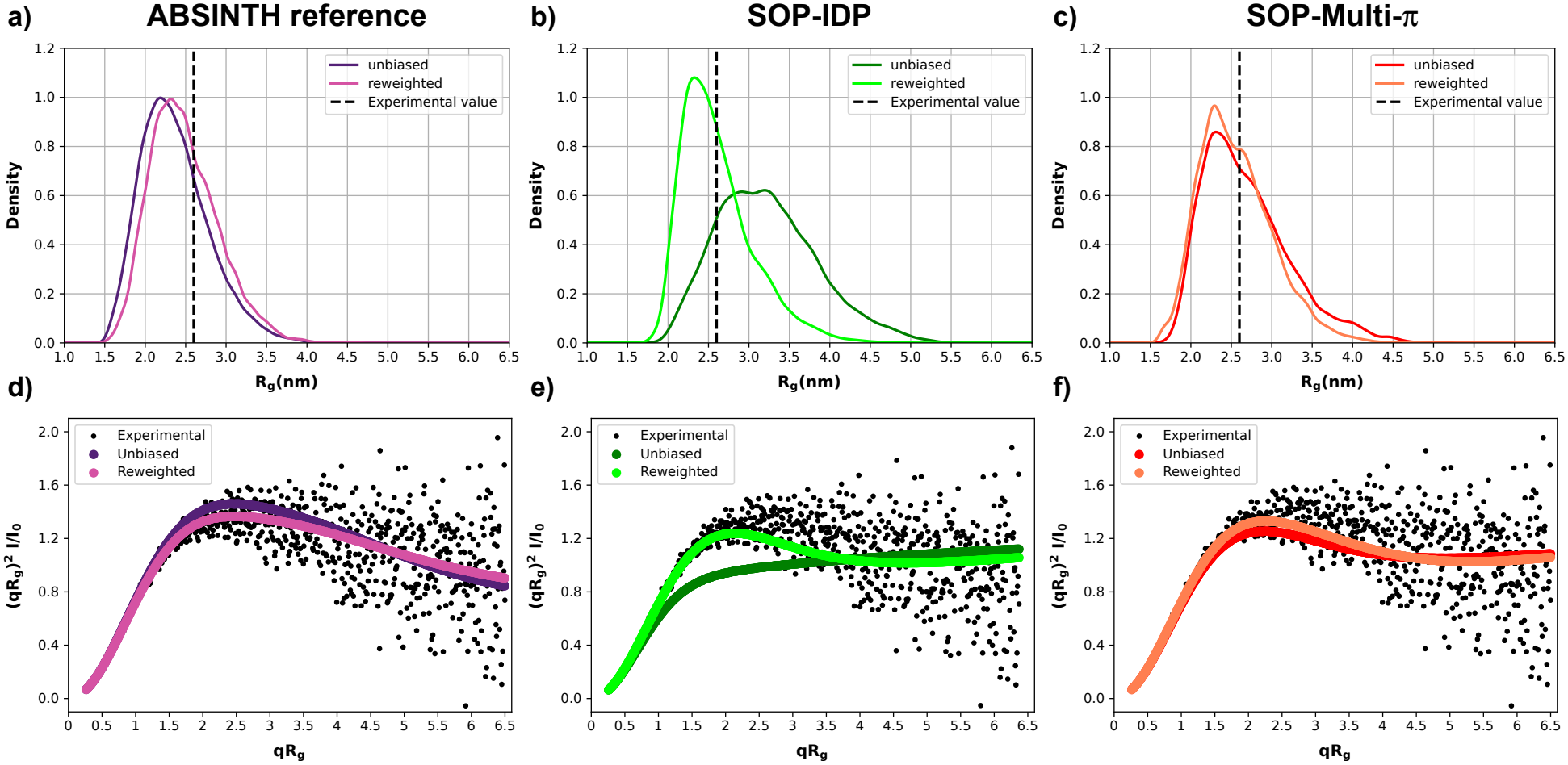
Comparison of radius of gyration (*R_g_*) distributions and SAXS profiles of A1-LCD before and after maximum entropy reweighting. (a-c) Unbiased and reweighted *R_g_* distributions for the ABSINTH reference ensemble and the atomistic ensembles obtained from SOP-IDP and SOP-multi-*π* backmap runs, respectively. The black dashed vertical lines indicate the experimental *R_g_* value. (d-f) Dimensionless Kratky plots for the corresponding ensembles before and after reweighting against experimental SAXS data. Black points represent the experimental data. Reweighting improves agreement with the experimental SAXS profile and alters the *R_g_* distributions to different extents across the three ensembles.

**Figure S8:**
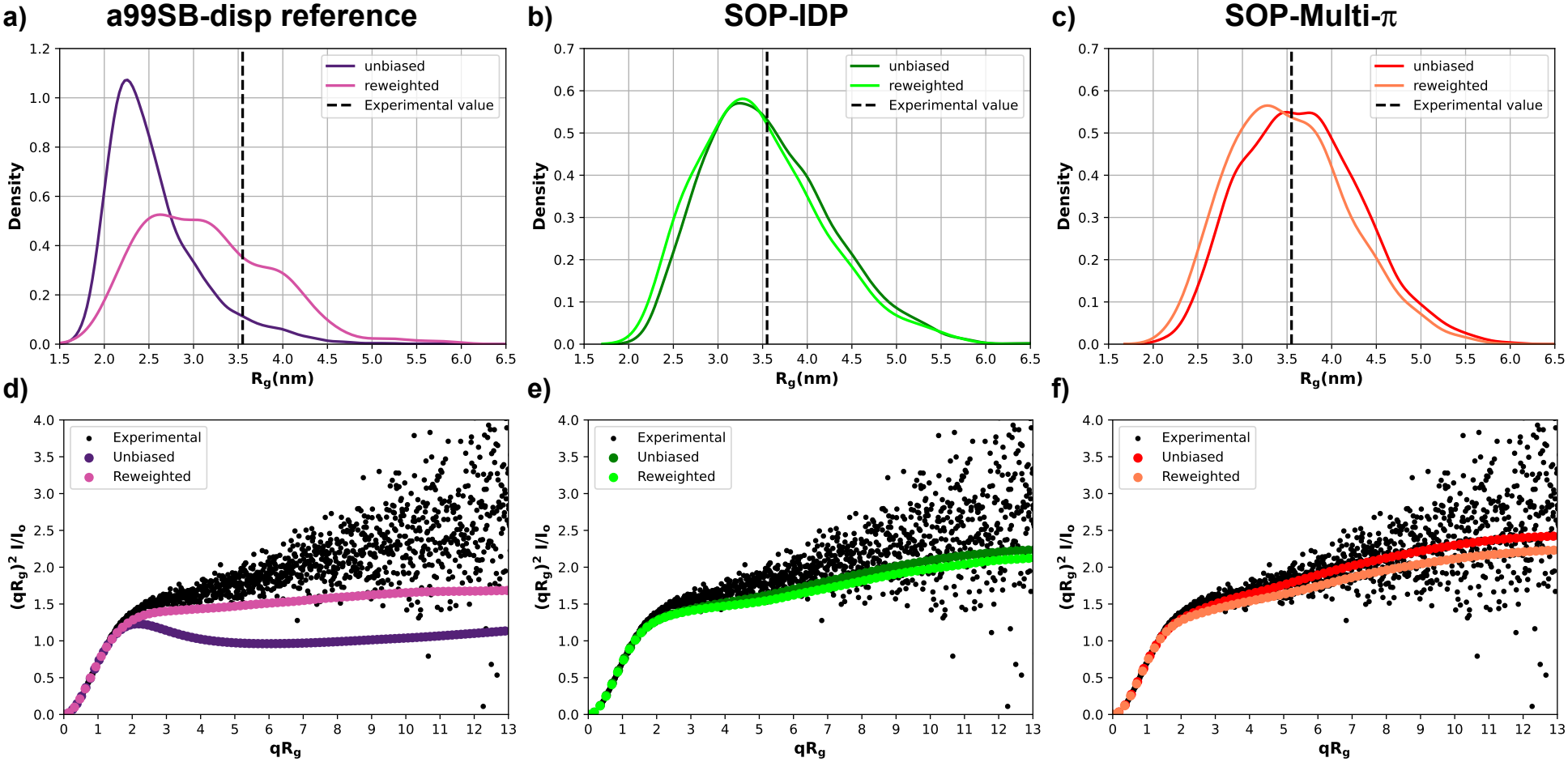
Comparison of radius of gyration (*R_g_*) distributions and SAXS profiles of *α*-synuclein before and after maximum entropy reweighting. (a-c) Unbiased and reweighted *R_g_* distributions for the a99SB-disp reference ensemble and the atomistic ensembles obtained from SOP-IDP and SOP-multi-*π* backmap runs, respectively. The black dashed vertical lines indicate the experimental *R_g_* value. (d-f) Dimensionless Kratky plots for the corresponding ensembles before and after reweighting against experimental SAXS data. Black points represent the experimental data.

### Structural differences between the source-enriched populations of A1-LCD

To understand how the conformations supplied by SOP-multi-*π* and ABSINTH differ from one another, we examined the structural variation within and between the clusters preferentially populated by the two ensembles. We compared the number and distribution of intrachain contacts and the chemical identities of the residues forming these contacts. We further examined whether these differences persist when the two ensembles have similar distributions of *R_g_* and cluster populations.

**Figure S9:**
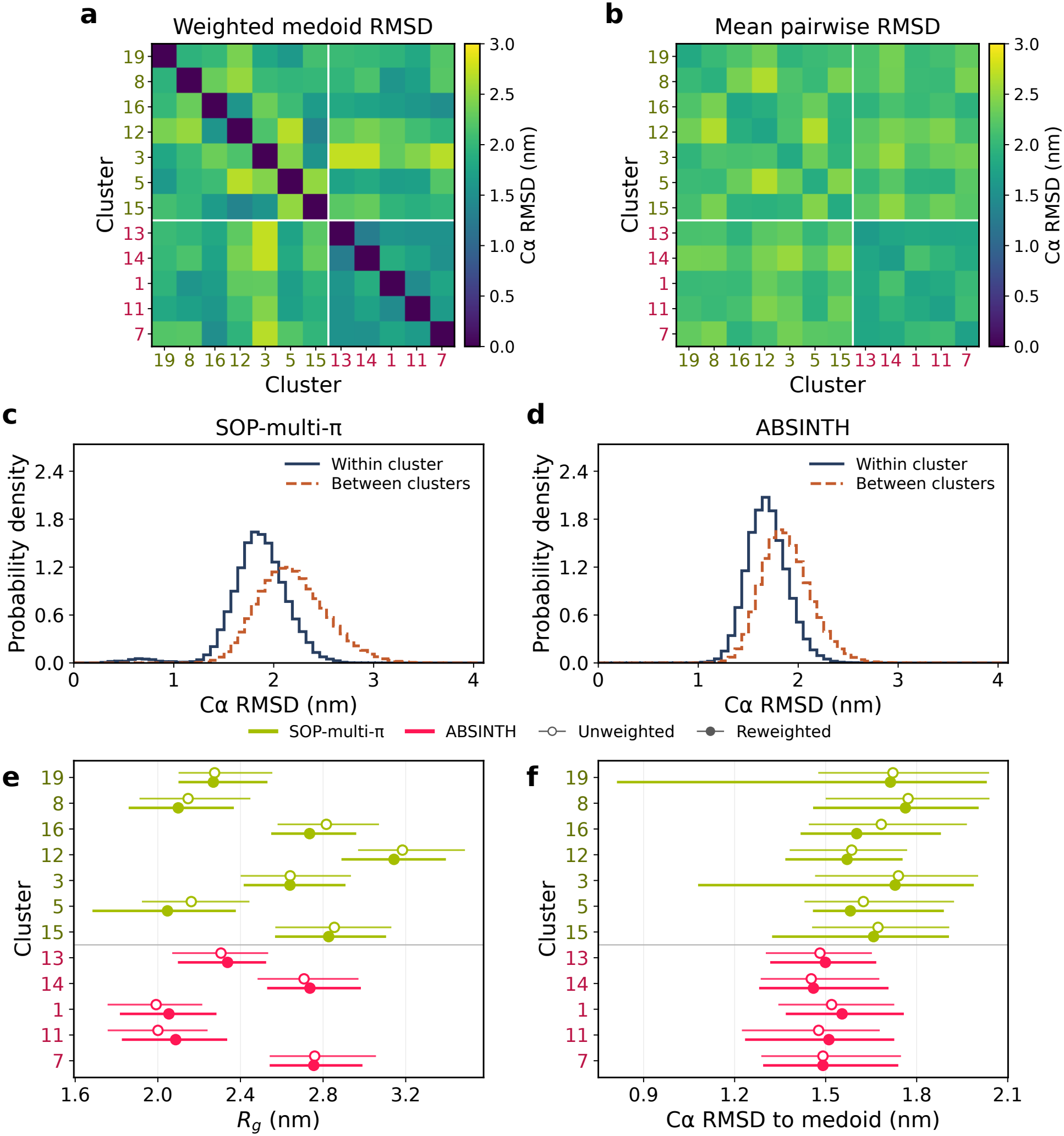
Structural variation within and between the SOP-multi-*π*- and ABSINTH-enriched clusters of A1-LCD. (a) Pairwise C*α* RMSD between the MaxEnt-weighted medoids of the selected clusters. (b) Mean pairwise C*α* RMSD between conformations sampled from the reweighted populations of these clusters. (c,d) Distributions of pairwise C*α* RMSD between conformations belonging to the same cluster (solid lines) and to different clusters (dashed lines) for SOP-multi-*π* and ABSINTH, respectively. The two distributions in each panel are normalized separately. (e) Distributions of *R_g_* and (f) C*α* RMSD from the corresponding cluster medoid before and after reweighting. Open and filled circles represent the unweighted and reweighted medians, respectively, while the horizontal lines span the 10th-90th percentiles of the corresponding distributions. Green and pink denote the SOP-multi-*π*- and ABSINTH-enriched clusters, respectively.

**Figure S10:**
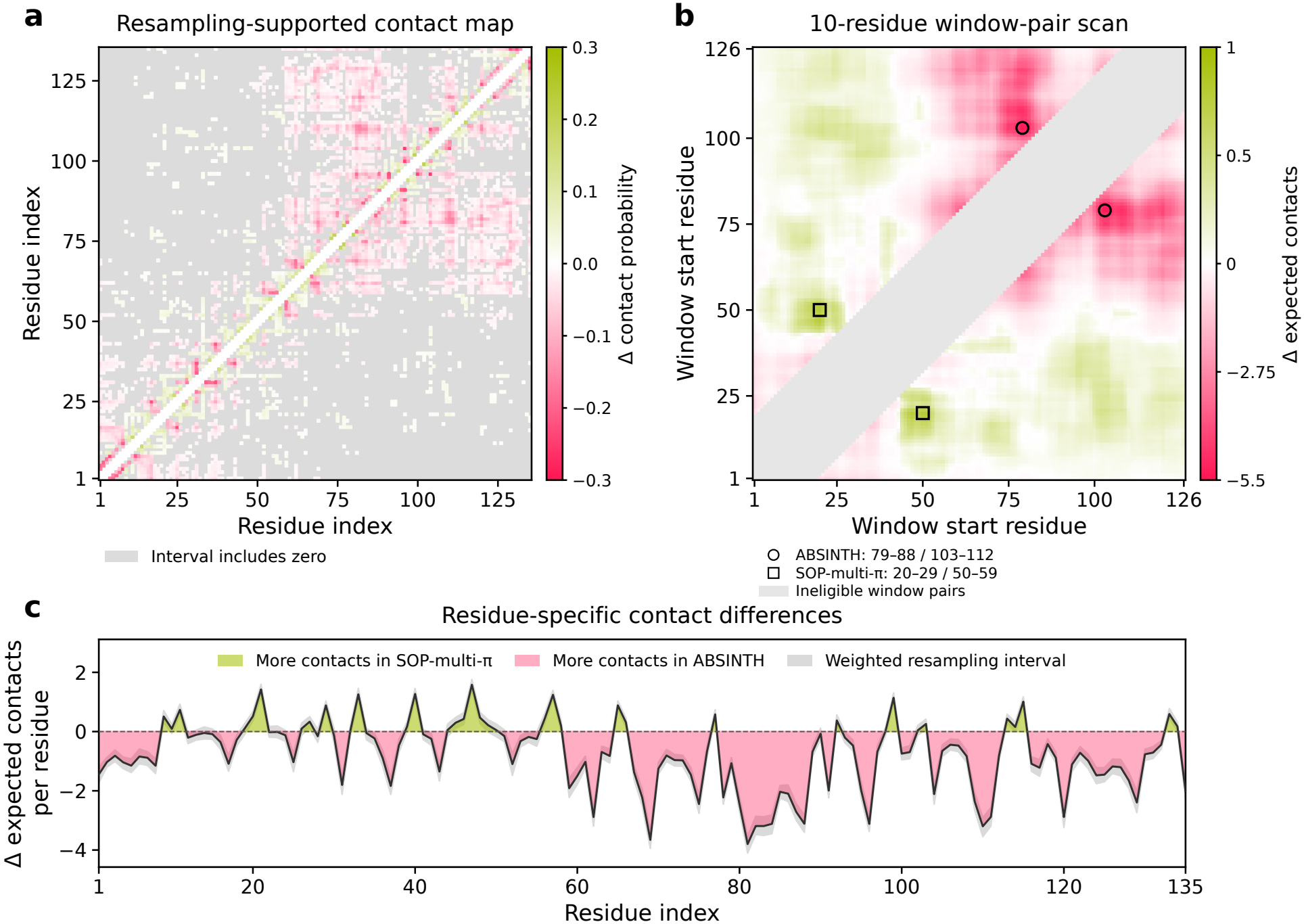
Differences in residue contact patterns between the reweighted SOP-multi-*π*- and ABSINTH-enriched populations of A1-LCD. (a) Contact-probability difference map showing residue pairs for which the weighted resampling intervals exclude zero. Residue pairs whose intervals include zero are shown in grey. (b) Differences in the expected number of contacts between pairs of ten-residue segments along the chain. Only segment pairs with a minimum sequence separation of ten residues between their constituent residues are included. Circles and squares indicate the segment pairs showing the largest contact differences in favour of ABSINTH (79-88 and 103-112) and SOP-multi-*π* (20-29 and 50-59), respectively. Grey regions indicate segment pairs excluded from the analysis. The positive and negative portions of the colour scale span different numerical ranges. (c) Difference in the expected number of contacts formed by each residue, calculated over all eligible residue pairs. The grey shaded region represents the weighted resampling interval. In all three panels, differences are calculated by subtracting the ABSINTH values from the corresponding SOP-multi-*π* values.

**Figure S11:**
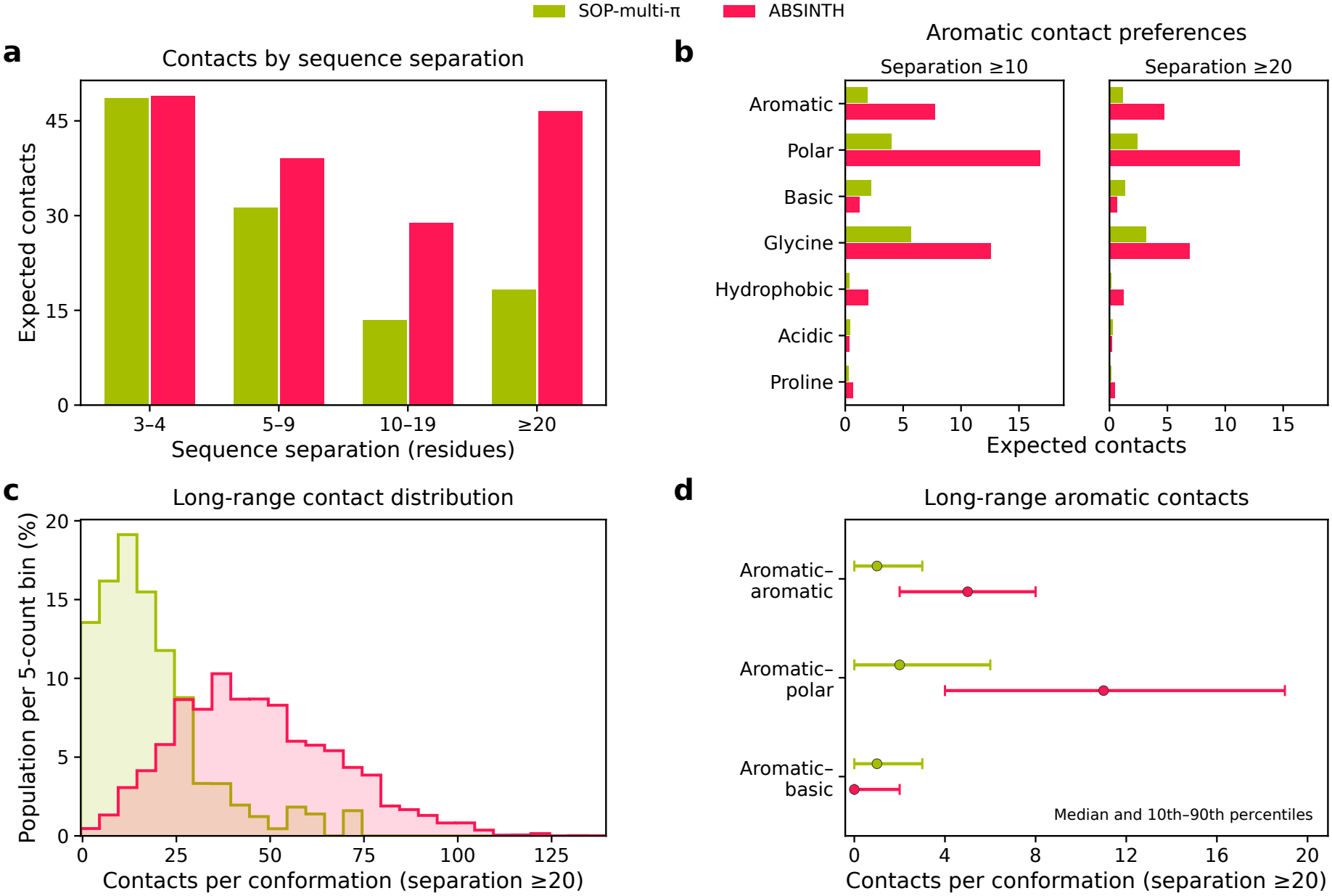
Sequence separation and chemical identities of the residues forming contacts in the reweighted SOP-multi-*π*- and ABSINTH-enriched populations of A1-LCD. (a) Expected number of contacts between residues separated by 3-4, 5-9, 10-19, and at least 20 positions along the sequence. (b) Expected number of contacts formed by aromatic residues with different classes of amino acids at sequence separations of at least 10 (left) and 20 (right) residues. (c) Distribution of the number of contacts per conformation between residues separated by at least 20 positions along the sequence. Each bin spans five contact counts and represents the corresponding percentage of the reweighted population. (d) Distributions of aromatic-aromatic, aromatic-polar, and aromatic-basic contacts per conformation at sequence separations of at least 20 residues. The circles represent the medians, while the horizontal lines span the 10th-90th percentiles of the distributions. Green and pink represent the SOP-multi-*π*- and ABSINTH-enriched populations, respectively.

**Figure S12:**
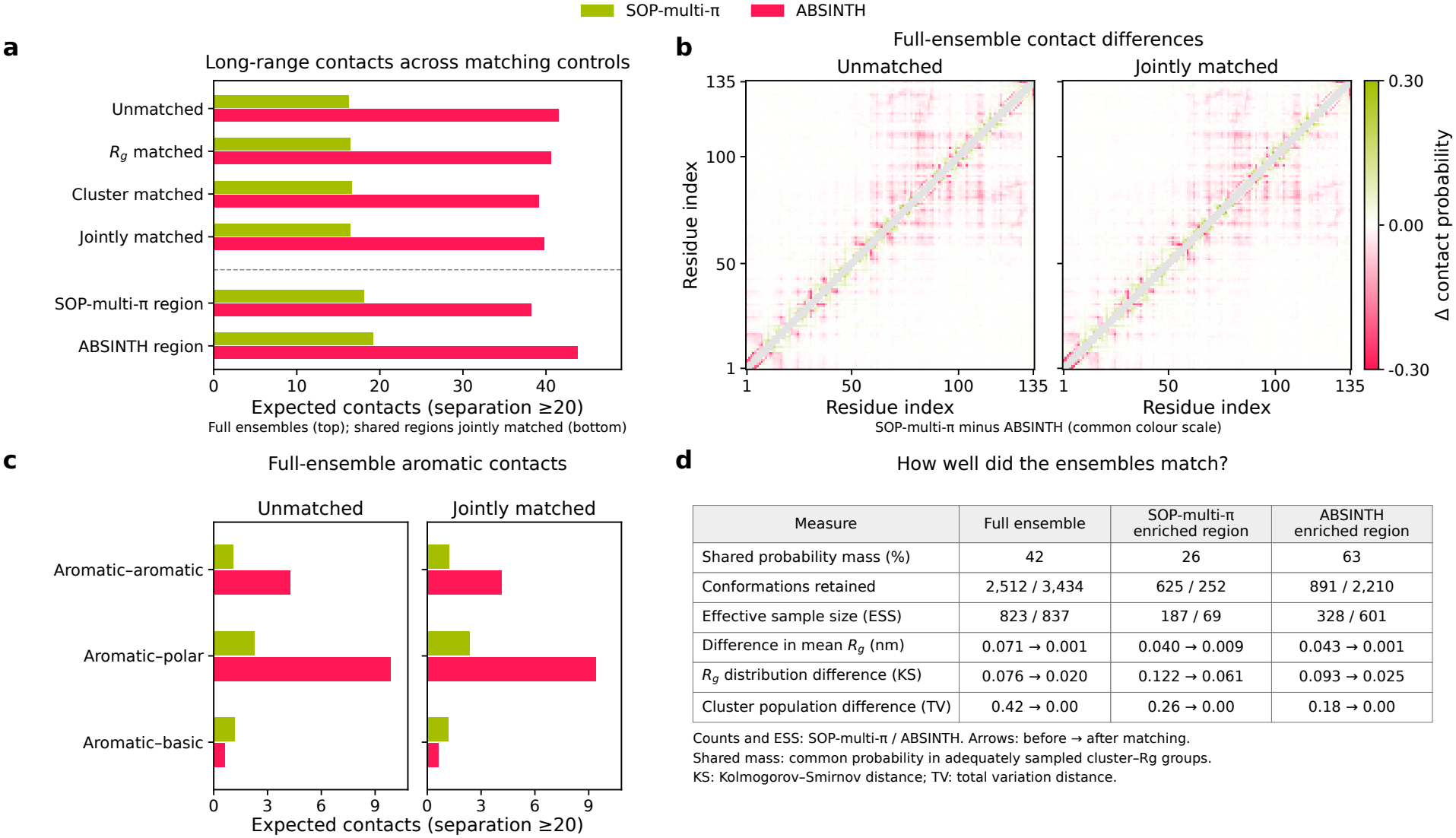
Comparison of residue contact patterns in the independently reweighted SOP-multi-*π* and ABSINTH ensembles of A1-LCD after matching their chain dimensions and cluster populations. (a) Expected number of contacts between residues separated by at least 20 positions along the sequence. The first four pairs of bars compare the full reweighted ensembles before matching, after matching their *R_g_* distributions, after matching their cluster populations, and after matching both distributions. The last two pairs of bars show the corresponding comparisons within the SOP-multi-*π*- and ABSINTH-enriched sets of clusters, after matching both distributions within each set. (b) Contact-probability difference maps for the full ensembles before and after matching both distributions, shown on the same colour scale. The differences are calculated by subtracting the ABSINTH contact probabilities from those of SOP-multi-*π*. (c) Expected numbers of aromatic-aromatic, aromatic-polar, and aromatic-basic contacts at sequence separations of at least 20 residues in the full ensembles before and after matching both distributions. (d) Summary of the extent of overlap between the two ensembles, the number of conformations retained, the effective sample sizes, and the differences in their *R_g_* distributions and cluster populations before and after matching. The shared probability mass represents the overlap between the two populations across adequately sampled cluster and *R_g_* groups. The numbers of retained conformations and effective sample sizes are reported in the order SOP-multi-*π*/ABSINTH. KS and TV denote the Kolmogorov-Smirnov and total variation distances, respectively.

**Figure S13:**
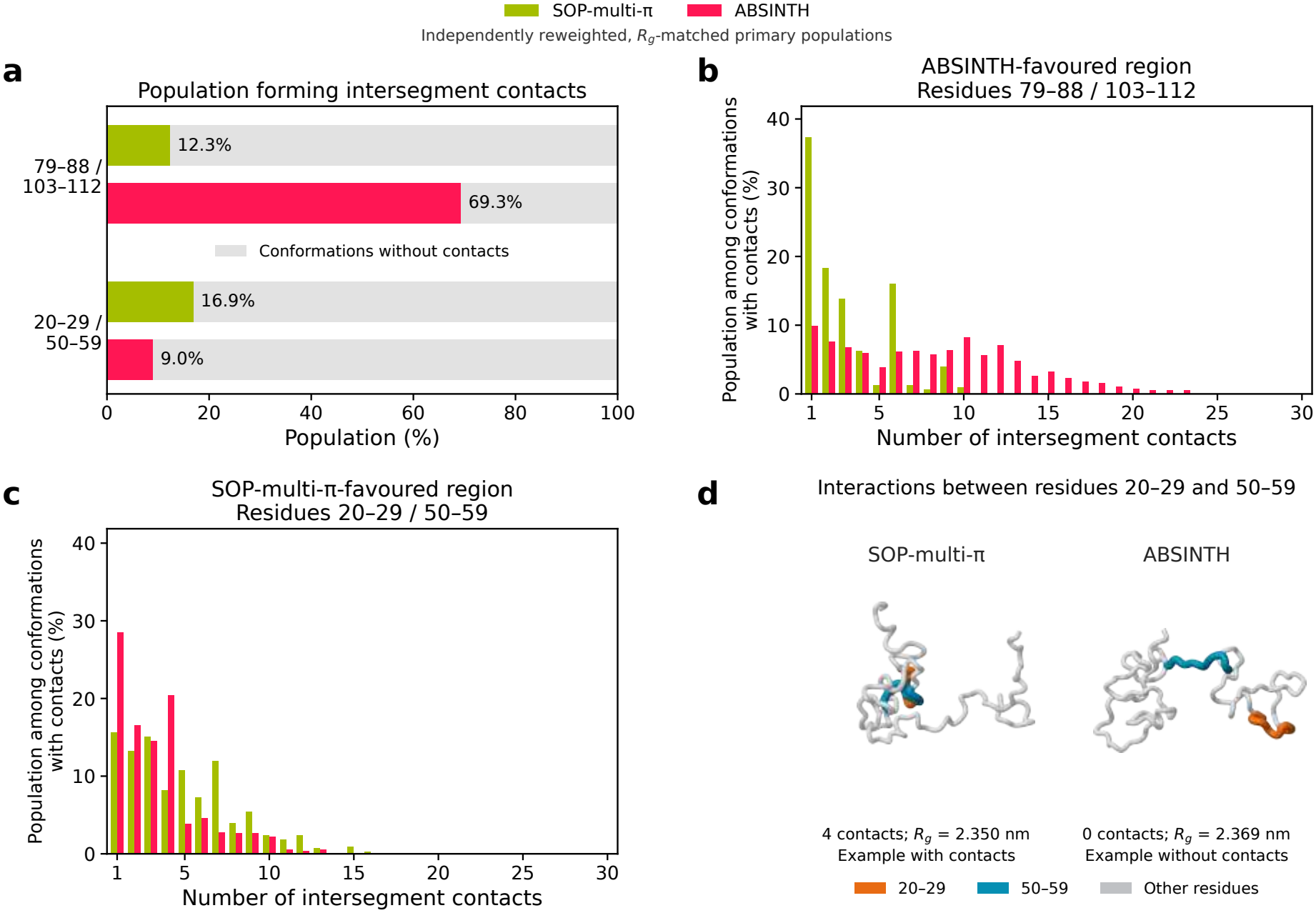
Contacts between selected segments of A1-LCD in the independently reweighted SOP-multi-*π*- and ABSINTH-enriched populations after matching their *R_g_* distributions. (a) Percentage of each population forming at least one contact between positions 79-88 and 103-112, and between positions 20-29 and 50-59. The grey portions of the bars represent conformations without contacts between the corresponding segments. (b,c) Distributions of the number of contacts between positions 79-88 and 103-112, and between positions 20-29 and 50-59, respectively. These distributions are normalized over only those conformations of each population that form at least one contact between the corresponding segments. (d) Two conformations with similar *R_g_* values illustrating different arrangements of positions 20-29 (orange) and 50-59 (cyan), with the remainder of the chain shown in grey. The conformation from SOP-multi-*π* forms four contacts between these segments and was selected from the conformations forming contacts, whereas the conformation from ABSINTH forms no contacts. The two structures illustrate possible arrangements of these segments rather than the average structures of their respective populations.

### Leave-one-cluster-out analysis of *α*-synuclein

**Figure S14:**
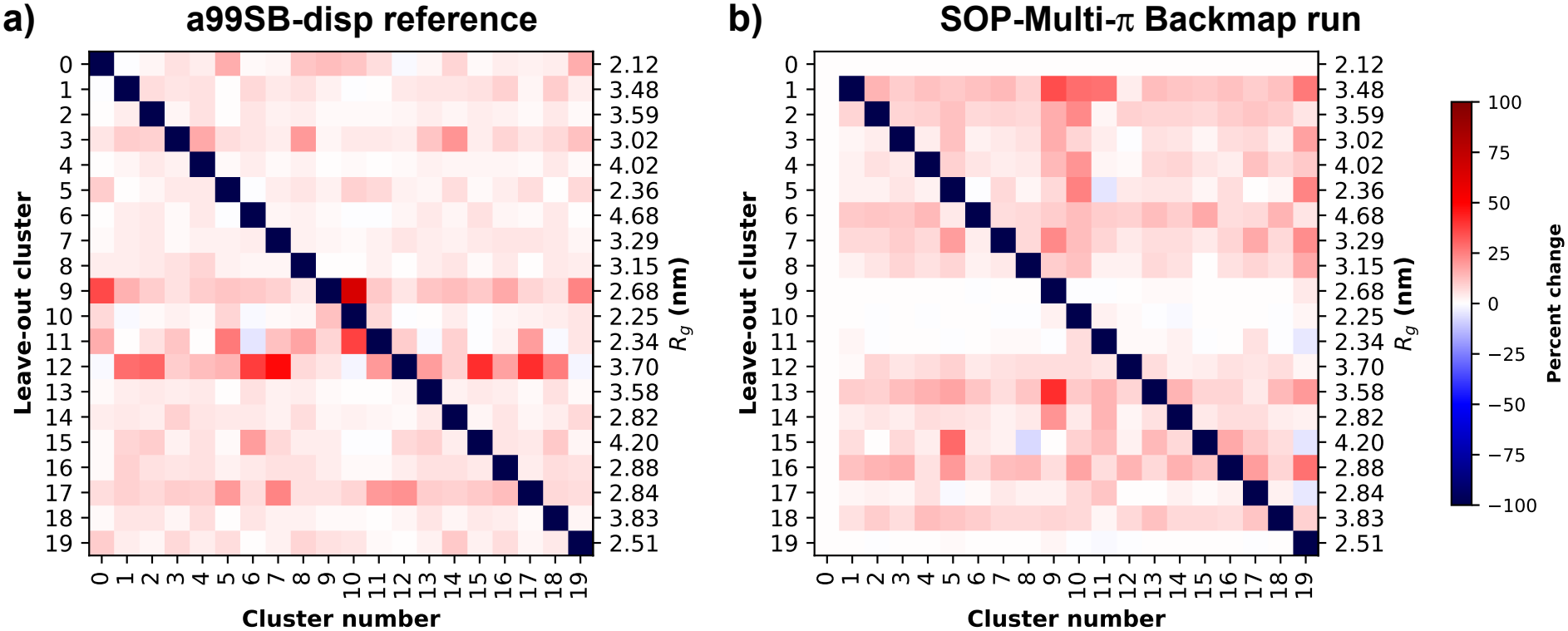
Leave-one-cluster-out analysis for *α*-synuclein clusters with different source ensembles: (a) a99SB-disp reference and (b) SOP-multi-*π* backmap run.

